# One rule to wire them all: head direction rings and grid tori

**DOI:** 10.64898/2026.12.18.775151

**Authors:** Caswell Barry, William de Cothi, Sarah Shipley

## Abstract

Head direction cells and grid cells are held to be the clearest examples of continuous attractors in the mammalian brain, a ring and a torus of population activity. Hallmarks of these attractors appear in young animals before they explore, suggesting that both are established during development rather than learned from the environment. Yet the developmental rules that configure these attractors are unknown. We modelled a developing sheet of neurons in which interactions between cells organise unstructured spontaneous activity into periodic waves that propagate across the sheet, while Hebbian plasticity learns from them. The waves took one of two forms, set by how the cells responded to input. Where cells operated in the linear range of their input–output curve, the waves formed bands; where they operated near firing threshold, so that an increase in input raised their firing more than an equal decrease lowered it, they formed a hexagonal lattice. Hebbian learning from propagating bands produced recurrent connectivity that supported a ring attractor, and learning from an obliquely propagating lattice produced a toroidal attractor. More complex patterns did not persist, and a periodic pattern in two dimensions repeats along at most two independent directions, so a torus is the most complex attractor that such a sheet can produce. This framework predicts that attractor phase is distributed topographically across the adult tissue, repeating periodically; published recordings from mouse entorhinal cortex favour such a map. Thus, a single developmental rule is sufficient to configure both of these continuous attractors, each inheriting its shape from a pattern set chiefly by the operating point of the cells.

## Introduction

Neural population activity often occupies a low-dimensional manifold, a small subset of the states that the population could express^1,2^. The clearest examples are continuous attractors, in which recurrent connectivity confines activity to a manifold whose shape mirrors that of the variable it represents. In insects, fish, and mammals, the population activity of head direction cells^3^ lies on a ring^2,4–6^. The population activity of each module of entorhinal grid cells^7,8^ also lies on a torus^9,10^. In models, both attractors require connectivity that depends only on the difference in preferred direction or grid phase between cells, so that activity can rest at, and move smoothly between, any point on the manifold^11^.

Both attractors appear to be in place before the spatial firing that they support has stabilised. In rat pups, head direction cells fire coherently before eye opening^12–14^; their preferred directions drift together, preserving the offsets between cells. Similarly, the population activity of medial entorhinal cortex lies on a torus from the tenth postnatal day (P10), before pups explore^15^ and some ten days before adult-like grid firing appears^16–18^. Rats reared without experience of flat, bounded space also express grid firing within a few trials of first encountering it^19^. Together, these observations suggest that both attractors are established by mechanisms intrinsic to the developing circuit rather than learned from the environment.

How these attractors acquire their connectivity during development, however, remains unknown. Their connectivity must be precise, because small departures from it are likely to break the continuum into a few preferred states towards which activity drifts^20–23^. Most models sidestep the question, specifying the connectivity by hand^11,24–27^. Others learn it from sensory and self-motion signals as the animal explores^28,29^. Units resembling head direction cells and grid cells also emerge in networks trained on spatial inputs^30,31^, to predict upcoming observations^32–34^, or to integrate self-motion^35–38^. Yet none explains how both attractors come to be in place before the animal has explored.

An alternative is that developing circuits wire themselves through their own spontaneous activity, which shapes many developing systems^39^. Waves that sweep across the retina guide the refinement of retinotopic maps^40–42^, and before eye opening, spontaneous activity in ferret visual cortex is already organised into periodic modules^43^. Periodic patterns of this kind, known as Turing patterns, form in any sheet of neurons that excite their neighbours and inhibit a wider surround, provided the sheet amplifies its own activity sufficiently^44–46^. The hexagonal pattern of the continuous attractor model of grid cells forms in the same way^11^, and such patterns have been proposed to set the discrete spacings of grid modules^47,48^. A Turing pattern that moves across the sheet may also suffice to configure a network that supports a continuous attractor. As it propagates, the activity shared by any two cells comes to depend only on their separation, so Hebbian plasticity would learn translation-invariant connectivity, as a continuous attractor requires. A pattern moving across a transient topographic layer has been proposed to configure the grid cell network^49^, and waves imposed on a model sheet from random directions can give it a coupling that supports a grid whose orientation drifts^11,50^. It is not known, however, whether unstructured spontaneous activity, with no ring or torus specified in advance and no pattern imposed from outside, suffices to configure a network that supports a continuous attractor, or whether one developmental rule could configure both of the clearest attractor manifolds in the brain, the ring and the torus. Nor is it known what would determine which of them forms, or what limits the attractors that a sheet can produce.

Here, we show that one developmental rule is sufficient to pre-configure either attractor network, each inheriting its shape from the pattern that the developing sheet forms. We modelled a developing sheet of neurons, standing for any population, cortical or subcortical, whose coupling depends on distance, such as presubiculum, parasubiculum, or medial entorhinal cortex. This coupling specifies only local excitation and wider inhibition, and contains neither a ring nor a torus. In the model, unstructured spontaneous activity organises itself into a propagating periodic pattern, from which Hebbian plasticity, strengthening connections between cells active together and making those between cells active apart inhibitory, learns translation-invariant connectivity that lets movement-like input carry activity smoothly around the ring or around both circles of the torus. Which attractor forms depends chiefly on the operating point of the cells, whereas the reach of inhibition sets only the spacing of the pattern. Where cells operate in the linear range of their input–output curve, the sheet forms bands, from which plasticity learns a ring attractor, and where they operate near firing threshold, responding more to an increase in input than to an equal decrease, it forms a hexagonal lattice, from which plasticity learns a toroidal attractor.

No pattern more complex than a hexagonal lattice persisted, suggesting that a torus is the most complex attractor that a two-dimensional sheet can produce in this way. Experimentally, this framework makes two predictions. First, spatially periodic activity that propagates across the sheet is a necessary precursor of a functioning attractor, so it should be seen in each sheet before its attractor is established. Second, development should leave a topographic trace in the adult, in which the position of a cell on the attractor depends on its position in the tissue, giving a periodic map of grid phase in medial entorhinal cortex and a banded map of preferred direction where a ring forms. Analysis of existing datasets from mouse medial entorhinal cortex provides evidence for such a map of grid phase.

## Results

### A developing sheet forms bands or a hexagonal lattice, depending on how its cells respond

To ask whether a developing circuit could configure its own attractor, we modelled a two-dimensional sheet of neurons, each exciting its near neighbours and inhibiting a wider surround (Figure 1A). We described each cell, *i*, by a single variable, its activity, *u_i_*, measured from the resting level and saturating at −1 and +1. As in neural field models of cortex^45,46^, activity may stand for a firing rate averaged over tens of milliseconds or a coarser measure of the activity of a neuron or small group of neurons, such as the calcium signal that accompanies bursts of spikes. In the first of three equations, the activity of each neuron changes with time constant τ, towards a saturating tanh function of its recurrent input, *c_i_*, less its adaptation, *a_i_*,

**Figure 1.**
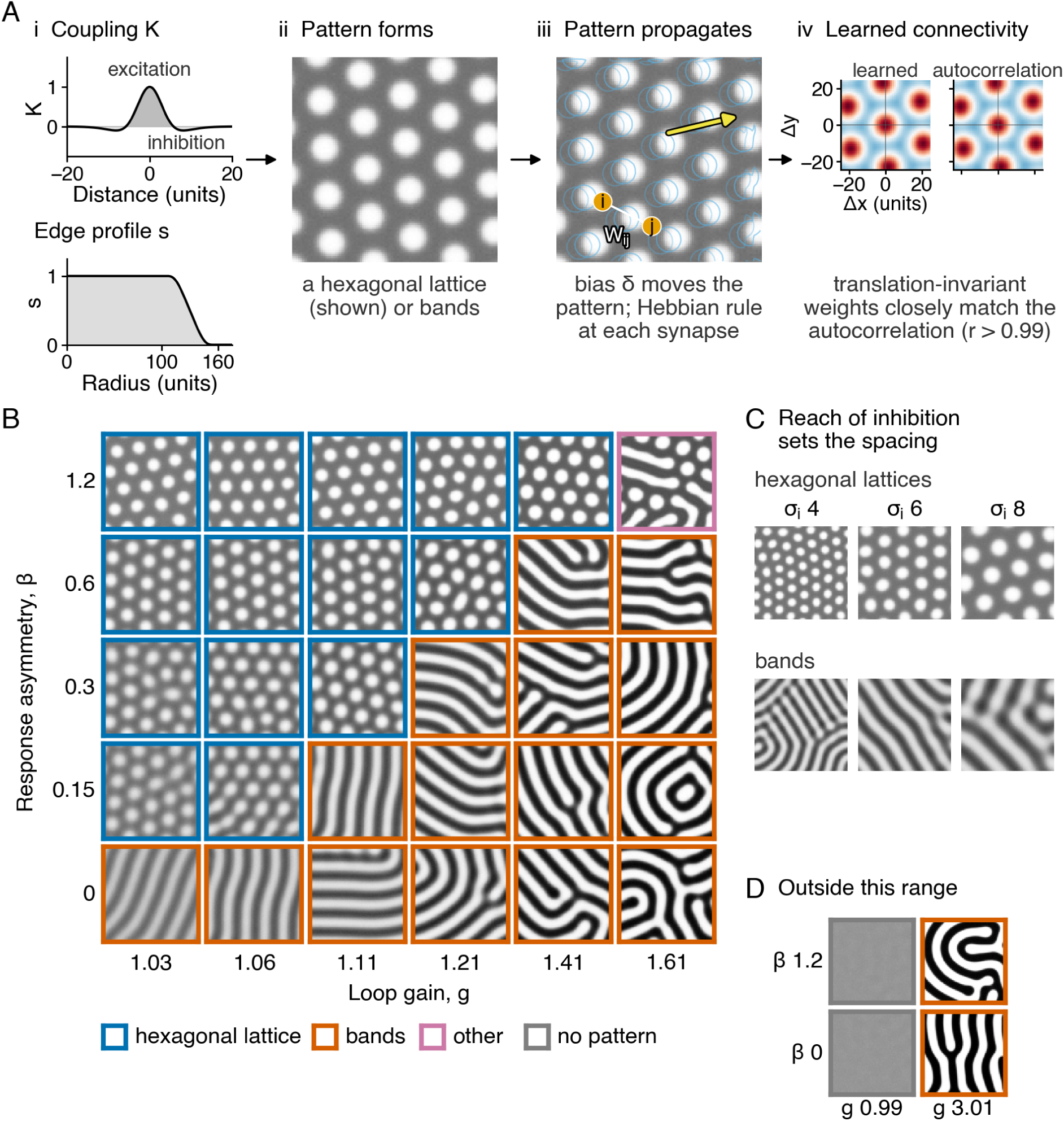
A developing sheet forms bands or a hexagonal lattice, depending on how its cells respond. (A) The model. (i) Coupling, K, an excitatory Gaussian minus a broader inhibitory one, and edge profile, s. (ii) A hexagonal lattice at the end of learning (β = 1.2; central 100 × 100 units, as in all square panels). (iii) The bias moves the pattern (blue outlines, earlier positions; arrow, direction of propagation) while a Hebbian rule acts at each synapse without feedback onto activity. (iv) Translation average of the learned connectivity, W̄ (red, positive; blue, negative) beside the autocorrelation of the pattern in (ii), *C*. (B) Pattern map of the full model after 1,000 τ, each image from a seed of the class that most of 10 seeds reached, which colours its border (STAR Methods). (C) Hexagonal lattices (top, β = 1.2) and bands (bottom, β = 0) at σᵢ = 4, 6, and 8 units (σₑ = σᵢ/2), formed without adaptation or bias (STAR Methods). (D) Snapshots below threshold (g = 0.99) and far above it (g = 3.01).

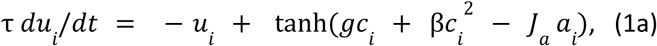

where *g*, *β* and *J_a_* are constants (Table 1). This saturating function is quadratic in the recurrent input *c_i_*, but linear in adaptation *a_i_*, reflecting that a cell near its firing threshold responds more to an increase in input than to an equal decrease, with *β* setting the size of this asymmetry. The adaptation of each neuron slowly follows its activity with time constant τ_a_, so that a neuron active for a sustained period becomes less responsive,

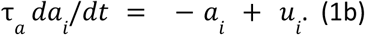

The recurrent input to neuron *i*, at position vector ***x****_i_*, sums the activity of every neuron *j*, at position vector ***x****_j_*, weighted by a Mexican-hat coupling kernel, *K*, which is the difference between a narrow excitatory two-dimensional Gaussian and a broader inhibitory one,

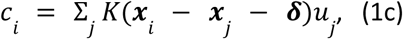

where ***δ***, the directional bias, is a small vector, the same for every neuron, that shifts the coupling so that each neuron modulates those positioned slightly ahead, in the direction of the propagating wave, more strongly than those slightly behind. Neurons were simulated as a regular square array, and lengths are in units of the spacing between adjacent neurons (about 9 to 11 µm; Table M1). The sheet had no periodic boundaries; instead, the response of each neuron, *i*, was scaled by an edge profile, s(***x****ᵢ*), that was one across a central disc 200 units in diameter and fell smoothly to zero over a further 60 units (Figure 1A; STAR Methods).

**Table M1.** Parameters and their biological equivalents. (for a wavelength of 180 to 220 µm and τ of 10 to 20 ms)

| Symbol | Meaning | Value | Unit | Biological equivalent |
|---|---|---|---|---|
| τ | time constant of activity | 1 | τ | 10 to 20 ms (membrane time constant) |
|  | array spacing | 1 | unit | 9 to 11 µm |
| λ | pattern wavelength used in analysis | 19.6 | units | 180 to 220 µm (fitted; Figure 4E) |
| σ<sub>e</sub>, σ<sub>i</sub> | widths of excitation and inhibition | 3, 6 (σ<sub>i</sub> = 4 or 8 in Figure 1C) | units | 28 to 34 µm; 55 to 67 µm |
| L | diameter of the full-strength disc | 200 (300 in one run) | units | 1.8 to 2.2 mm |
| M | width of the fading margin | 60 (smooth); 20 (sharp) | units | 0.55 to 0.67 mm; 0.18 to 0.22 mm |
| g | loop gain | 1.11 (standard settings); 1.14 (m = 2); 1.10 (no adaptation; all tests) |  | recurrent excitation and inhibition, and excitability |
| β | response asymmetry | 0 (bands); 1.2 (hexagonal lattices); 0 to 1.2 (pattern map) |  | operating point relative to firing threshold |
| τ<sub>a</sub> | adaptation time constant | 50 | τ | 0.5 to 1 s |
| J<sub>a</sub> | adaptation strength | 0.01 (standard settings); 0.04 (m = 2) |  | spike-frequency adaptation; slow afterhyperpolarisation |
| m | adaptation number, J<sub>a</sub> τ<sub>a</sub>/τ | 0.5 (standard settings); 2 (strong adaptation) |  | not measured |
| \|***δ***\| | directional bias, 13° from the x axis | 0.1 (standard settings); 0.05 (with m = 2) | units | 0.9 to 1.1 µm; 0.5 to 0.6 µm |
| σ | noise | 0.02 | τ<sup>−1/2</sup> |  |
| Δt | integration step | 0.1 (learning, pattern formation); 0.2 (tests) | τ | 1 to 2 ms; 2 to 4 ms |
| τ<sub>w</sub> | plasticity time constant | 15,000 (standard settings); 3,000 to 60,000 | τ | 2.5 to 5 min; 0.5 to 20 min |
| Δt<sub>w</sub> | interval between weight updates | 4 | τ | 40 to 80 ms |
| T | duration of learning | 60,000 (standard settings); 9,000 to 120,000 | τ | 10 to 20 min; 1.5 to 40 min |
|  | learning window | 49 × 49 (radius 24) | units | radius 0.22 to 0.27 mm |
| J<sub>h</sub> | strength of homeostasis (irregular matrix) | 1 |  | plasticity of intrinsic excitability<sup>80</sup> |
| τ<sub>h</sub> | time constant of homeostasis | 1,000 | τ | 10 to 20 s |
| σ<sub>ζ</sub> | displacement of units from the array (irregular matrix) | 0.1 or 0.2 | units | 1 to 2 µm |
| v | speed of propagation under the standard settings (derived) | about 0.11 (hexagonal lattices); 0.05 to 0.06 across the stripes (bands) | units τ<sup>−1</sup> | 50 to 125 µm s<sup>−1</sup>; 20 to 70 µm s<sup>−1</sup> |

Four quantities have direct biological counterparts, of which the first, the loop gain, *g*, measures how strongly the sheet amplifies its own activity and is set by the strength of recurrent excitation and inhibition as well as by cellular excitability. The response asymmetry, *β*, which weights the quadratic term, stands for the curvature of the input–output curve about the resting point. The adaptation number, *m* = *J_a_ τ_a_/τ*, combines the strength of adaptation, *J_a_*, with its duration. Finally, the directional bias, ***δ***, gives propagating activity a consistent direction (Figure 1A), as asymmetric connections do for developmental waves in the cerebellum and retina^51,52^, and as developmental waves in slices of entorhinal cortex propagate from lateral to medial^53^.

Each run of the full model started from weak random activity, and we classified the pattern after 1,000 τ (Figure 1B; STAR Methods). Below a threshold loop gain of about 1, the sheet damped any pattern and remained at rest (Figure 1D), whereas above it uniform activity gave way to a periodic pattern, bands or a hexagonal lattice of bumps. Far above threshold (1.8 to 4 times), activity saturated and the sheet formed bands regardless of the response asymmetry (Figure 1D). We therefore studied loop gains from threshold to 1.6 times threshold, where both patterns formed.

As in any Turing system, the spacing of the pattern was set by the reach of excitation and inhibition rather than by the size of the sheet^44,45^; its wavelength grew in proportion to the widths of the two Gaussians when both were scaled together (Figures 1C and S1B; STAR Methods), and in the main runs the disc spanned about ten wavelengths.

Which pattern formed depended on the response asymmetry, *β*, and on how far the loop gain lay above threshold (Figure 1B). Cells with a symmetric response, a *β* of zero, formed bands at every loop gain, whereas any positive *β* produced a hexagonal lattice just above threshold in all 10 seeds at every value tested, and the lattice gave way to bands further above threshold unless the asymmetry was strong (at *β* = 1.2 it persisted to loop gain 1.41). Similar patterns formed with an ordinary sigmoid in place of tanh(*gc + βc²)*, bands when cells rested at the middle of the curve and a hexagonal lattice just above the threshold for patterning when they rested nearer its foot (Figure S1E; STAR Methods), so that *β* can be interpreted as the point on the input–output curve at which a cell operates.

### Plasticity learns the autocorrelation of a propagating Turing pattern

Two properties of the sheet, neither required to form a pattern, made both bands and lattices propagate. A slight directional bias (0.1 units) moved the pattern in one direction without changing its shape, and weak adaptation (m = 0.5) drove activity away from recently active cells^54,55^ (STAR Methods). With the same settings for both patterns, hexagonal lattices propagated at 50 to 125 µm s⁻¹ and bands at 20 to 70 µm s⁻¹, comparable to retinal waves (about 100 µm s⁻¹)^40^. These speeds take τ to be a membrane time constant of 10 to 20 ms (Table M1), and would be proportionally slower if τ stood for a longer averaging period.

Every synapse could change while the pattern propagated, according to a standard Hebbian covariance rule,

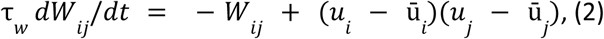

where ū_i_ is the running mean activity of each neuron and τ_w_ is the time over which plasticity integrates. A plain Hebbian rule, with subtractive normalisation, learned equivalent connectivity and also formed rings and tori (Table S2; STAR Methods). Connections were local, each neuron connecting to every neuron in the surrounding 49 × 49 neighbourhood, which reached about 220 to 270 µm, or 1.2 wavelengths, to each side. Learning broke down when developing synapses provided even a tenth of the recurrent input; we therefore treated them as silent, like the many glutamatergic synapses that lack functional AMPA receptors in immature neural circuits^56^.

Averaged over the plasticity window, the rule drives each weight towards the covariance of the activity of the two cells it connects^57^. Because the pattern propagated, all pairs of cells separated by the same vector experienced the same co-activity wherever they lay, so each weight *W_ij_* converged to a function of that separation alone, the spatial autocorrelation of the pattern, *C* (r > 0.99 in the run of Figure 1Aiv),

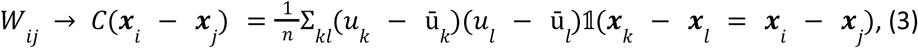

where indices *k* and *l* each run over every neuron in the sheet, 𝟙 is the indicator function, equal to 1 when neurons *k* and *l* have the same separation as neurons *i* and *j* and 0 otherwise, and *n* is the number of pairs for which the indicator is 1. In that run, only 0.3% of the power of the learned connectivity, W, depended on position, a fraction that we call its position-specific share, q. Such a translation-invariant connectivity can maintain the pattern equally well at any position, the defining property of a continuous attractor.

To find which stable patterns the learned connectivity supported, we substituted it for the coupling of the sheet and let activity settle from 400 random initial states. On a ring attractor, bands can rest at any phase (the offset of the pattern along its wavevector), and on a torus a lattice can rest at any pair of phases along two of its wavevectors. Because no phase is favoured over another, even a weak moving input carries the activity with it. Each W retained a small position-specific component (Figure S3A), so we tested it alongside its translation average, W̄, the idealised connectivity averaged over position, which approximates *C*. Bands were learned from noise on 20 seeds and hexagonal lattices on 40, at one operating point each (β = 0 or 1.2), for 60,000 τ (STAR Methods).

### Propagating bands give rise to a ring, and an obliquely propagating lattice to a torus

We first asked what shape of attractor the learned connectivities supported. At rest, activity drifted slowly towards a few preferred positions (Figure S5A to S5E), so we sampled each attractor by pushing activity gently across it. The push displaced the recurrent input to every cell by the same small amount (0.4 units, about 2% of a wavelength), as the directional bias does, and moved the pattern at more than 80% of the speed expected without this pinning (STAR Methods). Under every learned connectivity, we let activity settle from 100 random initial states. We then pushed the pattern across the surface of the sheet, in a direction drawn at random for each start, as an input related to self-motion might. The states that it passed through traced out the manifold along which activity could move (Figure 2A; Figure S2; STAR Methods). As a control, we sampled the sheet in the same way before learning, using the coupling that had formed the pattern.

**Figure 2.**
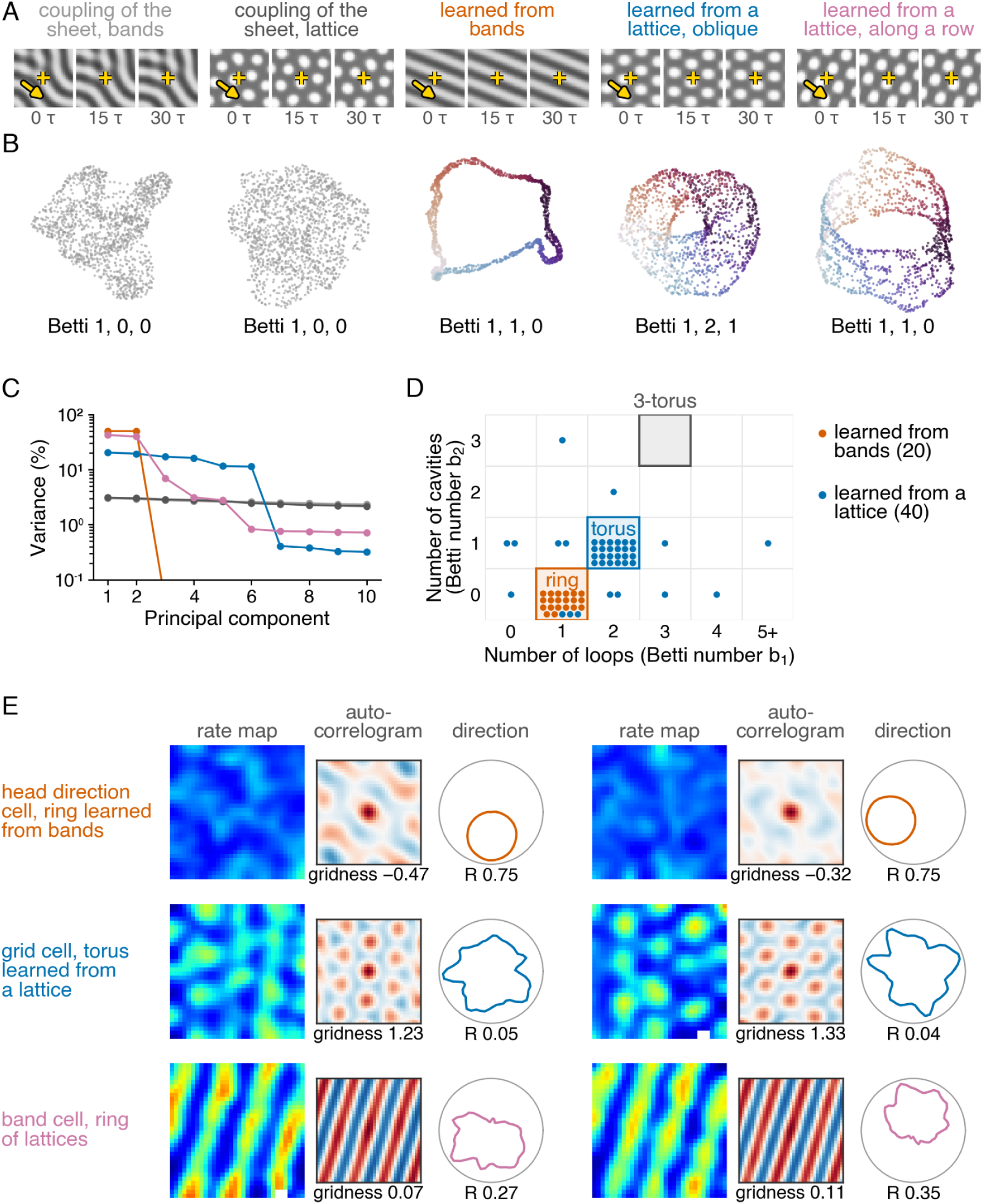
Propagating bands give rise to a ring, and an obliquely propagating lattice to a torus. (A) One run under each connectivity (labelled), all from the same random start and pushed gently in the same direction, at intervals of 15 τ (arrow, its direction; cross, a fixed location on the sheet). Pink marks a ring of lattices throughout, the connectivity learned from a lattice that had propagated along one of its rows of bumps, under which the lattice could move along one axis only. (B) UMAP embeddings of 1,500 of the states visited, coloured by the phase of the first wave (grey, the coupling of the sheet), with their Betti numbers, the counts of connected pieces, loops, and cavities. (C) Variance of the first ten principal components (colours as in A); a ring occupies two, the cosine and sine of its wave, and a torus six, two for each of its three waves. (D) Loops and cavities (Betti numbers b₁ and b₂) of the states visited by every learned network, counted above the cut that separates them from noise. Vermilion, 20 networks learned from bands; blue, 40 learned from lattices; boxes, the counts of a ring, a torus, and a 3-torus. (E) Two example cells of each kind, each with its rate map (one colour scale; white, bins rarely visited), autocorrelogram and gridness, and firing against direction (polar, normalised to its peak) and vector length, R. The ring learned from bands was pushed with the angular velocity of the head (firing against head direction), and the torus and the ring of lattices along a simulated foraging path at constant speed (firing against running direction; Figure S4).

A nonlinear embedding of the first six principal components of the states visited (UMAP^58^) showed a circle for the connectivity learned from bands and a torus for that learned from an obliquely propagating lattice, one moving at an angle to its lines of symmetry (Figure 2B). Persistent homology, which counts the loops and cavities of a cloud of points, confirmed both shapes, finding the single loop of a ring for bands and the two loops and cavity of a torus for the lattice, each persisting four to sixteen times longer than any similar patterns in shuffled data (Figure 2B; STAR Methods).

Under the coupling of the cell sheet itself, which holds bands or a lattice at any orientation, persistent homology found no loop for either pattern, and the states visited spread over many dimensions, with no principal component carrying more than 3.1% of their variance. In contrast, two components carried 99.8% of the variance under the connectivity learned from bands, and six carried 95.9% under that learned from the oblique lattice (Figure 2C). Learning thus selected a single orientation and, with it, a ring or a torus. Neither attractor was built into the coupling, which specifies only how strongly two cells interact at a given distance. Both were absent under the coupling alone and present once the learned connectivity had replaced it.

We next asked how reliably learning produced a ring or a torus. We classed each learned connectivity according to the following criteria. A band network was a ring if its settled states filled at least 80% of the phases expected of evenly spread states and its pattern followed a moving input with a tracking gain (distance moved relative to the input) of at least 0.85. A lattice network was a torus if its tracking gain was at least 0.9 along both wavevectors and its pattern visited at least 80% as many phases as the input. By these criteria, 18 of the 20 networks learned from bands were rings (Wilson 95% interval 0.70 to 0.97) and 25 of the 40 learned from lattices were tori (0.47 to 0.76). On these tori, activity followed a moving input along both wavevectors as closely as with their translation averages (Figure S3). Persistent homology found the topology of a ring in every connectivity learned from bands and that of a torus in 21 of the 25 classed as tori, the other four having missing or extra loops or cavities (Figure 2D; Table S4).

In the hexagonal lattices, whether a torus formed depended on the angle between the direction in which the lattice propagated and the nearest of its lines of symmetry (Figure S3C; Table S1). These mirror lines run every 30°, alternately along the wavevectors of the lattice and along its rows of bumps. Of the 40 lattices, none of the eight that propagated within 2° of a line of symmetry gave a torus, against three of the five at 2.9° to 3.5° and 22 of the 27 further away (Table S4). Translation-invariant connectivity requires motion that changes the relative phase of every pair of waves, which propagating bands do but a lattice propagating along a row of bumps or a wavevector does not (STAR Methods). Six of the eight lattices within 2° of a line instead gave a ring of lattices, on which the lattice could move along one axis only (Table S4).

To ask how single cells would fire in each attractor, we assumed that self-motion pushes the pattern in proportion to the angular velocity of the head or the running velocity of the animal, a coupling the model does not learn. When the push was scaled so that one turn of the head should carry the bands of a learned ring through one cycle, the bands kept pace (1.01 cycles per turn) and each cell fired at a single head direction (vector length 0.72, median of 36 cells), resembling mammalian head direction cells (Figure 2E). Equally, the lattice of a learned torus was pushed along the path of a simulated foraging animal and followed it along both axes (the pattern moving 1.00 and 0.95 times as far as the animal along them, medians over four paths), so that its cells fired in hexagonal grids whatever the running direction (gridness^59^ 0.99, median of 36 cells, Figure 2E).

On a ring of lattices, in contrast, the pattern followed only the component of the path along its rows of bumps. The fields of its cells therefore merged into parallel bands (Figure 2E). Along the other axis (the held axis) the learned connectivity kept the lattice in place. As the animal ran along this axis the lattice leaned slightly in the running direction but did not move on, so each cell fired more when the animal ran one way than the other (Figure S4A to S4E). Lattices that had propagated close to a line of symmetry, but not along it, gave an intermediate result. Their connectivity held the lattice less firmly, so that it partly followed the path along the held axis, which stretched the grids without merging their fields and weakened the tuning to running direction (Figure S4F and S4G). The resulting firing patterns, which range from parallel bands to stretched grids, resemble those of the band cells and other spatially periodic, non-grid cells recorded in rat medial entorhinal cortex and parasubiculum^60^.

Learning a torus also depended on three properties of the sheet (STAR Methods). First, adaptation had to be weak, because the drift that it produces on its own runs along the lines of symmetry of the lattice, where no torus was learned. Strong adaptation (m = 2) rotated the lattice slowly towards an orientation with a row of bumps along the bias, whereas weak adaptation turned it by at most 1.5° (Figure S6A to S6D). Second, the sheet needed an edge that faded gradually. A sharp edge held rows of bumps in place during learning, and the Hebbian rule (Equation 2) stored these stationary rows in the connectivity, which afterwards resisted movement of the lattice (Figure S6E to S6I). Third, the direction of propagation had to stay consistent. When it varied as much as that of retinal waves^52^, or somewhat less, the lattice kept its orientation, but five of the six networks tested could not follow a moving input around both circles of the torus (Figure S6J to S6M). In contrast, learning tolerated small irregularities in the positions of the cells, provided that the total input and the excitability of each neuron were normalised (Figure S7).

### Properties of the sheet determine which attractor forms and how complex it can be

Properties of the sheet that have biological counterparts thus determine whether a ring or a torus is learned (Table S3). They also limit how complex the attractor can be. Whatever it started from, including squares, a twelvefold quasipattern, and eight random waves, the sheet ended with one wave (bands) or three (a hexagonal lattice) in 92% of windows about three wavelengths across (Figure 3A and 3B; Figure S8A to S8D). Both patterns are periodic, and a periodic pattern in two dimensions repeats along at most two independent directions. A sheet with coupling of one length scale, learning from a pattern of fixed orientation, can therefore configure nothing more complex than a torus (STAR Methods; see also ^61^).

**Figure 3.**
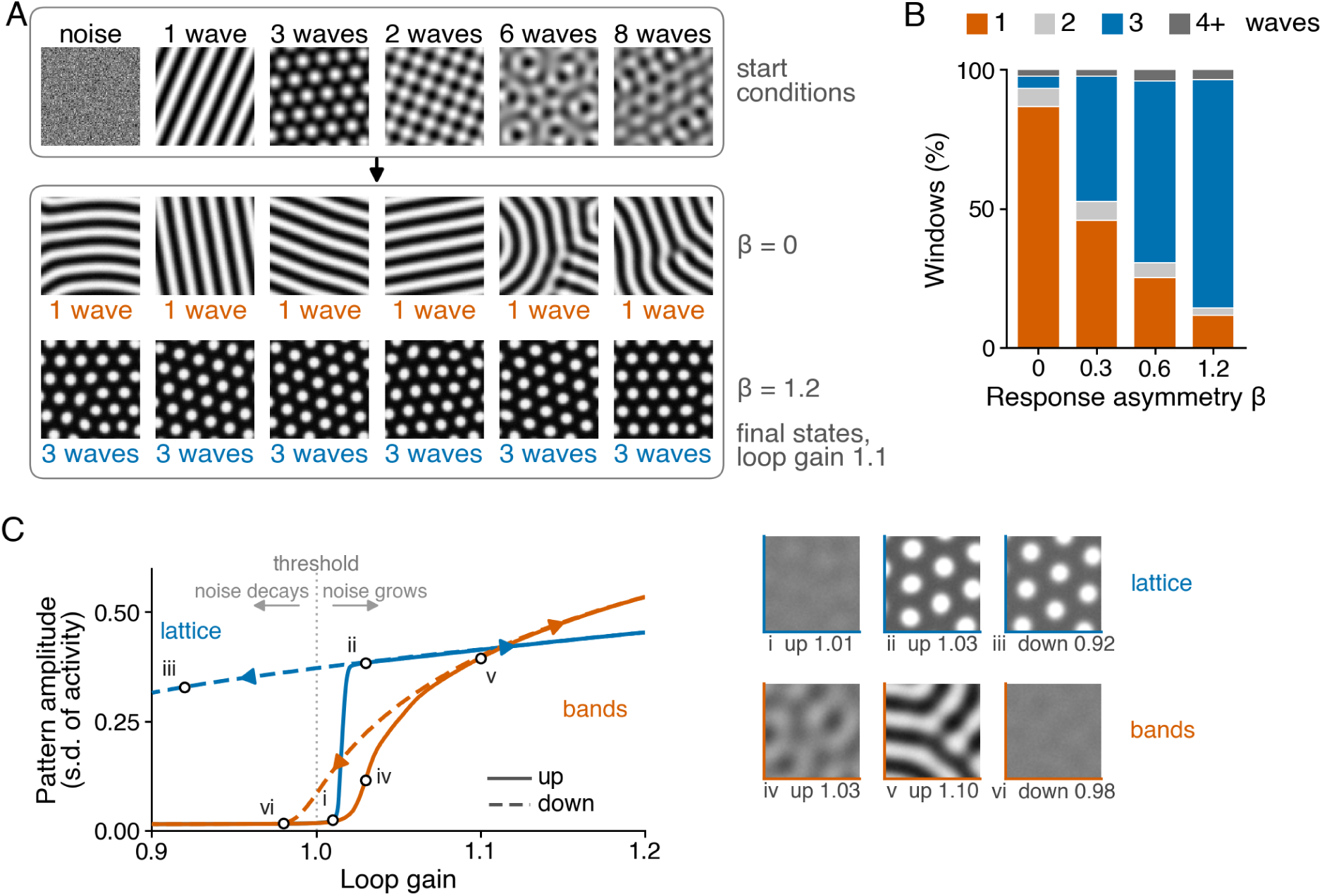
With single-scale coupling and a fixed-orientation pattern, a sheet configures at most a torus. (A) Six kinds of start (top; noise, bands, a hexagonal lattice, squares, a twelvefold quasipattern, and eight random waves) and the state each reached at loop gain 1.1 (bottom; seed 1), each labelled by the number of waves it holds (for final states, in most windows; as in B; Figure S8A to S8D). (B) Share of windows about three wavelengths across holding one, two, three, or four or more waves in the final states at each β, pooled over five loop gains, six starts, and two seeds (1,500 windows of 60 states per bar; STAR Methods). (C) Pattern amplitude (standard deviation over the interior; median of 10 seeds) as loop gain was ramped up over 2,400 τ (solid) and back down (dashed), without adaptation or bias, for a hexagonal lattice (blue, β = 1.2) and for bands (vermilion, β = 0); dotted line, the linear threshold. Right, the central 60 × 60 units at the points marked i to vi (one run of each ramp); iv, the bands ramp just above onset, before its pattern had become bands (STAR Methods).

The same properties determine when a pattern, and the attractor learned from it, can appear during development. A linear analysis of the coupling shows that a pattern needs strong enough inhibition as well as enough loop gain. Until the total strength of inhibition exceeds a quarter of that of excitation, the sheet amplifies synchronous activity more strongly than any pattern (STAR Methods). When we raised loop gain steadily through threshold and then lowered it, a hexagonal lattice appeared abruptly in every seed, at a gain that approached the linear threshold as the rise was slowed, and persisted well below threshold once formed, whereas bands appeared and vanished gradually (Figure 3C; STAR Methods). Periodic activity should therefore emerge as inhibition strengthens and spontaneous activity desynchronises. Toroidal activity in developing rat medial entorhinal cortex follows this sequence, appearing between P9 and P10 as network activity desynchronises and inhibitory connectivity increases^15^, although the model has no developmental clock and so does not predict the timing itself.

### Learned connectivity predicts a periodic map of grid phase, which is supported by published data

Cells one wavelength apart experience the same phase of the developmental pattern and are therefore active together in every state of the learned attractor, predicting that cells with similar phases should recur periodically across the adult tissue. For a torus, the result would be a two-dimensional map of grid phase across medial entorhinal cortex. Averaged over all directions, the phase similarity of two cells in such a map is a Bessel function of their distance, J₀(2πr/λ), which falls to a trough at 0.61 wavelengths and recovers at 1.12 (STAR Methods). As expected, the learned tori followed this curve, since periodicity alone sets its shape (Figure 4A and 4B). In two-photon imaging of the medial entorhinal cortex of mice running along virtual tracks, the similarity of simultaneously recorded grid cells likewise fell below chance at 100 to 150 µm^62,63^ and rose again at greater displacements (Figure 4C). These two studies provide three curves of similarity against distance, one from Heys et al.^62^ and two, from modules of different grid spacing, from Gu et al.^63^. To compare the model with these curves, we simulated how each study would have measured a periodic map. Imperfections in the map and its measurement weakened the predicted profile without shifting its trough or recovery (Figure S9B; STAR Methods). We then fitted the wavelength and amplitude of the map to each curve.

**Figure 4.**
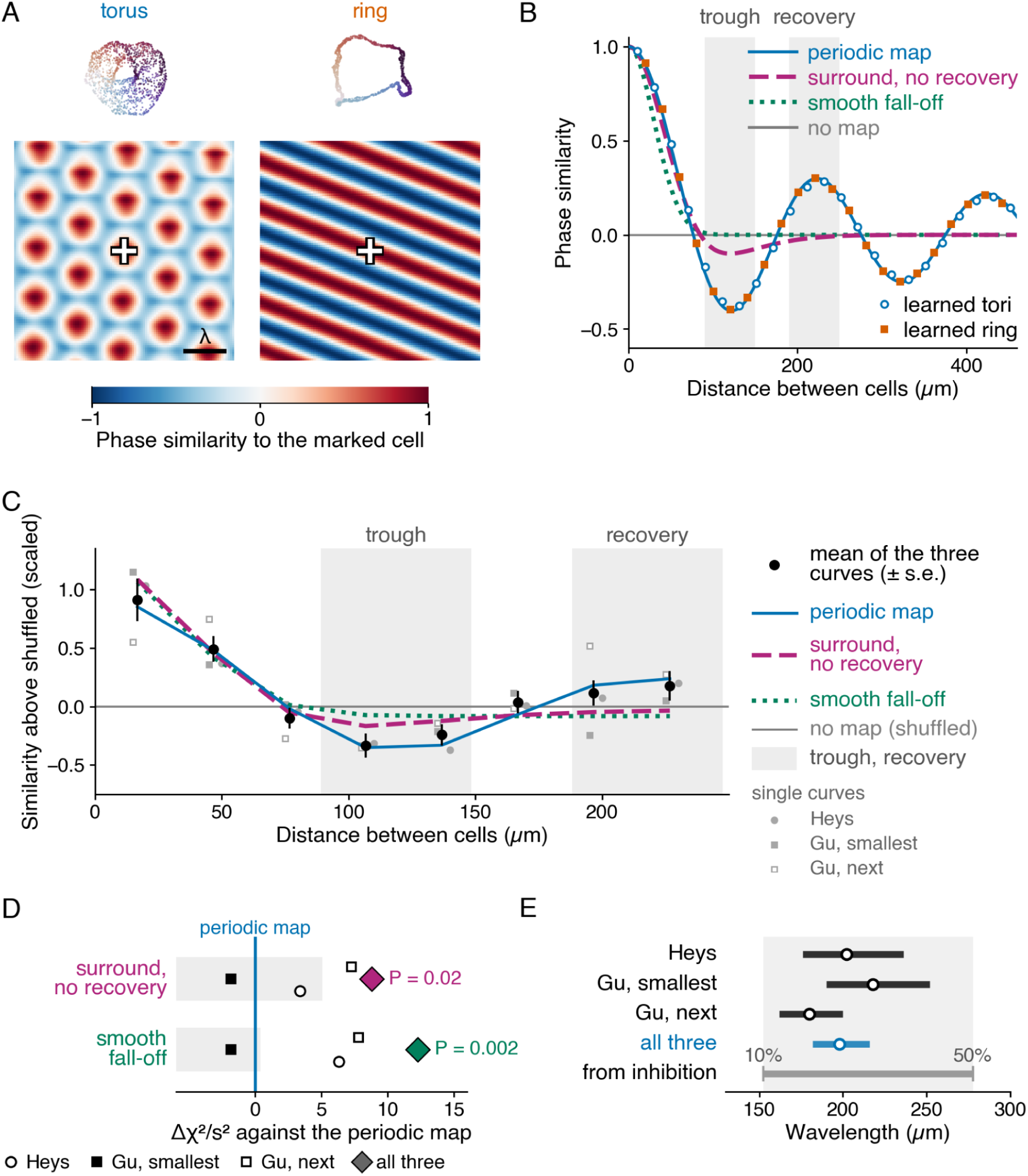
Learned connectivity predicts a periodic map of grid phase, which is supported by published data. (A) Predicted map of grid phase, the phase similarity of every cell to the marked cell (+) in a learned torus (left) and a learned ring (right), with the embedding of each attractor above; bar, one wavelength. (B) Phase similarity against distance predicted by a periodic map, J₀(2πr/λ), which has no fitted parameter and which three learned tori (circles, mean) and a learned ring (squares) followed, and by three accounts without periodicity, a surround without recovery (cells alike nearby and unlike at about 0.6λ; a Mexican hat with the shape of the coupling), a smooth fall-off (a Gaussian of width 30 µm), and no map; λ = 200 µm. Grey, the trough and recovery windows, where the accounts differ. (C) The three published curves weighted equally, each set to 0 at its shuffled level and scaled by its fitted similarity at the shortest distance, then averaged in 30 µm bins up to 240 µm, the range all three cover (black, mean ± standard error; grey, single curves, symbols as in D), with the fits of each account treated alike (lines; Figure S9D to S9F; STAR Methods). Grey bands, the trough and recovery windows at the shared wavelength of 198 µm. (D) Misfit of each account without periodicity relative to the periodic map, the difference in χ² divided by the misfit scale, s², of each curve, for the curve of Heys et al.^62^ (circles) and the modules of smallest (filled squares) and next-larger grid spacing (open squares) of Gu et al.^63^, each fitted through a simulation of the study with two parameters, and for the three curves together (diamonds); positive values, a worse fit than the periodic map. Grey, 95% of the sums simulated under each account; P, the share of simulated sums at least as large as the observed one (parametric bootstrap, 1,000 simulated data sets per account). (E) Developmental wavelength fitted to each curve and shared by the three (blue) (circles, best fits; bars, 95% intervals from the profile χ²), with the wavelengths implied by the reach of parvalbumin-positive inhibition (grey; Fernandez et al.^64^; STAR Methods).

Fitted in the same way, both forms of local clustering (a smooth fall-off and a surround without recovery) were rejected in favour of the periodic map by the three curves taken together (P = 0.002 and 0.02; Figure 4D; STAR Methods), although on its own the curve from the smallest modules of Gu et al.^63^ rejected the periodic map (Figure S9E). Each fit of the periodic map gave an amplitude a fifth to a third of that of a perfect map, and a single wavelength, 198 µm (95% interval 182 to 216 µm), fitted the three curves almost as well as separate wavelengths did (Figure 4E; separate fits in Figure S9D to S9F).

The wavelength in the model is about 3.3 times the width of inhibition (Figure 1C), so a wavelength of about 200 µm implies a Gaussian width of inhibition onto stellate cells of about 60 µm. Conversely, the fall-off of parvalbumin-positive inhibition onto excitatory cells beyond 100 µm^64^ implies wavelengths of 152 to 278 µm, which include every fitted wavelength (Figure 4E; STAR Methods). Learned rings instead left a banded map, in which preferred direction repeated along one axis and was constant along the other (Figure 4A), with the radial profile of a lattice (Figure 4B) but a two-fold angular structure at the trough, which a test could detect with as many cells as Gu et al. imaged^63^ (Figure S9C; STAR Methods).

## Discussion

Head direction rings and grid tori are present in young animals before they explore^14,15^. Here we show that a developing sheet of neurons can configure both from its own spontaneous activity, organised into a propagating Turing pattern from which a Hebbian rule learns translation-invariant connectivity. Propagating bands gave rise to a ring in 18 of 20 networks where cells operated in the linear range of their input–output curve, and a hexagonal lattice to a torus in 25 of 40 where they operated near firing threshold. Thus, a single developmental programme, differing only in the operating point of the cells, can generate the two best-characterised continuous attractors in the mammalian brain, the ring and the torus.

The mechanism applies to any population of neurons whose coupling depends on distance, and configures a ring or a torus according to the pattern that its sheet forms. It is therefore more general than earlier proposals for configuring the grid cell network, which were specific to grid cells and took their pattern from elsewhere, whether a separate, transient layer^49^, waves imposed on the network^50^, or spatially tuned input during exploration^29,30^. Here, the pattern forms among the learning cells themselves, through coupling that is later withdrawn. The learned connectivity also holds the lattice at a single orientation, which addresses the objection that a pattern on an aperiodic sheet rotates as readily as it translates^11,65^, and the sheet needs no periodic boundaries. Nor is either attractor built into the coupling that forms the pattern. This coupling specifies only local excitation and wider inhibition and, on its own, supported neither a ring nor a torus (Figure 2B and 2C).

The sheet modelled here, with coupling of one length scale and a learned pattern of fixed orientation, can configure at most a torus (Figures 3A and 3B; Figure S8). Quasipatterns, which are not periodic and can have more than two independent phases, could exceed this limit, but with the single-scale coupling none persisted, and with a coupling of two length scales a twelvefold quasipattern persisted only near threshold and never formed from noise while propagating (Figure S8F to S8L). The ceiling is consistent with grid fields that lack a global three-dimensional lattice in rats climbing a lattice maze and in flying bats^66,67^, and with a two-dimensional torus of grid cell activity in flying bats^68^.

The central prediction of the model is that propagating periodic activity precedes each attractor during development, and that the attractor does not form without it. Each sheet should show the corresponding pattern, a hexagonal lattice in medial entorhinal cortex before toroidal activity is established from P10^15^, and bands in the brain regions from which the head direction signal appears to originate, the dorsal tegmental and lateral mammillary nuclei^69^, before head direction cells first fire coherently. These cells can be recorded several days before eye opening, from P11 or P12^12,13^, and are already coherent in the anterodorsal thalamus^14^, which receives its directional signal from these nuclei. The interval may be short, because learning is rapid, potentially taking less than an hour (10 to 20 minutes if τ is a membrane time constant of 10 to 20 ms), and a propagating pattern is itself a ring or a torus in its population activity, so the two could seem to appear together in daily recordings. The pattern should also propagate in a consistent direction, because a stationary pattern imprints only a point attractor. Propagating periodic activity has not yet been observed in developing entorhinal cortex, whose activity in slices in the second postnatal week is synchronous^70^.

The adult circuit already shows two features that fit this account. First, development should leave a topographic map of phase in the tissue, as proposed for attractor networks with local connectivity^61–63^, but here with a period equal to the developmental wavelength. Recordings from the medial entorhinal cortex of mice, taken together, favour a weak periodic map of this kind over local clustering. The period should be about 3.3 times the reach of inhibition onto stellate cells, whose length constant has not been measured^64,71^. It remains to be seen whether the regions in which the head direction signal arises, or a cortical sheet such as parasubiculum^15^, contain a corresponding map, in which preferred direction repeats across the tissue in bands. Second, the model offers an explanation for the band cells reported in medial entorhinal cortex and parasubiculum^60^. A module whose lattice had propagated along one of its lines of symmetry would learn a ring of lattices instead of a torus, and its cells would fire in parallel bands (Figure 2E) or, if the lattice had propagated close to such a line, in grids stretched along one axis (Figure S4G).

The model also requires that each sheet operate just above the threshold for patterning, with entorhinal stellate cells responding supralinearly and the cells that form the ring more symmetrically, and that activity fade gradually towards the border of a module. Learning synapses must remain silent until learning is complete, because feedback from them tied the learned connectivity to position (Figure S6N and S6O). Development would therefore proceed in two modes, the first generating the pattern through coupling that need not be plastic or even synaptic, such as the gap junctions that synchronise local activity in neonatal cortex before synaptic networks replace them^72,73^. In the second, a signal independent of the activity of each synapse, such as the astrocyte-secreted factors that recruit AMPA receptors to silent synapses^74^, would let the learned connectivity be expressed as the developmental coupling is withdrawn. This transition might coincide with known developmental switches, such as the change in GABA from excitatory to inhibitory during the first two postnatal weeks in rodents^75^. The model thus predicts that the propagating pattern and the mature attractor rely on different forms of coupling, so that blocking the first would prevent an attractor from forming yet leave an established one intact.

Learning requires only that the pattern pass through every phase at one orientation, whether or not it follows the animal, so a weak and inaccurate coupling to the self-motion of the pup could move the pattern in place of adaptation and the bias, provided that its direction was nearly constant (STAR Methods). The model does not, however, learn to path integrate; that requires a later step in which experience calibrates velocity inputs^59,76^ until the attractor tracks the animal^28,49^ as locomotion matures^77^. Anchoring each attractor to landmarks, and coupling the ring to the torus so that one can update the other, would require further steps of this kind, each a separate hypothesis that this study does not test.

The main weakness of the mechanism is specific to the torus, which formed only if the lattice did not propagate nearly parallel to one of its lines of symmetry (Figure S3C), although five of the 27 lattices that propagated more than 3.5° from every line also failed (Table S4). If grid modules are reliably toroidal^10^, development must avoid this failure, for example by holding the lattice at an angle to its direction of propagation. Where it did not, cells should fire in bands, as above, and be tuned to running direction along the held axis (Figure S4).

One developmental rule could thus configure either the ring attractor of head direction cells or the toroidal attractor of grid cells before animals explore, each shaped by the pattern that its sheet formed. Nothing in the mechanism is specific to navigation, so wherever a ring or a torus forms among neurons whose coupling depends on distance, a propagating Turing pattern may precede it during development. Because the model sheet produced nothing more complex than a torus, rings and tori may be the dominant continuous attractors with a periodic structure in the brain, and any of higher dimension would need another origin. The mechanism also leaves open which variable an attractor comes to represent, because the inputs that move activity around it, signals of self-motion for head direction and grid cells, would be connected in a later step. Grid-like codes for abstract variables^34^, suggested by the six-fold fMRI signal in entorhinal and prefrontal cortex of people navigating a two-dimensional space of concepts^78^, could therefore arise from a torus configured by the same developmental programme and linked only later to the variables that it integrates.

## STAR Methods

### KEY RESOURCES TABLE

| REAGENT or RESOURCE | SOURCE | IDENTIFIER |
|---|---|---|
| **Deposited data** |  |  |
| Simulation outputs (run records, test records, and selected learned connectivities) | This paper | DOI: 10.5522/04/35400421 |
| Values re-plotted from published studies (Figures S9A and S9D to S9F) | Gu et al. 2018<sup>63</sup>; Heys et al. 2014<sup>62</sup> | Source data with each figure |
| **Software and algorithms** |  |  |
| Simulation and analysis code, with a manifest of commands | This paper | DOI: 10.5522/04/35400418 |
| Python 3.14 | Python Software Foundation | RRID:SCR_008394; python.org |
| PyTorch 2.14.1 | PyTorch Foundation | RRID:SCR_018536; pytorch.org |
| NumPy 2.4.2 | NumPy developers | RRID:SCR_008633; numpy.org |
| SciPy 1.17.1 | SciPy developers | RRID:SCR_008058; scipy.org |
| Matplotlib 3.10.8 | Matplotlib developers | RRID:SCR_008624; matplotlib.org |
| ripser.py 0.6.14 | Tralie et al. 2018<sup>79</sup> | github.com/scikit-tda/ripser.py |
| scikit-learn 1.8.0 | scikit-learn developers | scikit-learn.org |
| umap-learn 0.5.12 | McInnes et al. 2018<sup>58</sup> | github.com/lmcinnes/umap |

## RESOURCE AVAILABILITY

### Lead contact

Requests for further information and resources should be directed to and will be fulfilled by the lead contact, Caswell Barry.

### Materials availability

This study did not generate new materials.

### Data and code availability

- Simulation outputs have been deposited in the UCL Research Data Repository and are publicly available as of the date of publication (DOI: 10.5522/04/35400421). They comprise the record of each learning run and each test, and the learned connectivities shown in Figure 2 (lattice seeds 21 and 31, band seed 21). The code relearns the remaining connectivities, though not always in every detail (see Learning runs, below). Values re-drawn from published studies are provided as source data.
- All original code has been deposited in the UCL Research Data Repository and is publicly available as of the date of publication (DOI: 10.5522/04/35400418), with a copy on GitHub (github.com/DrCaswellBarry/one-rule-to-wire-them-all). A manifest lists the command and output file behind every figure panel and table.
- Any additional information required to reanalyse the data reported in this paper is available from the lead contact upon request.

## METHOD DETAILS

The table of parameters and Tables S1, S2 and S4 give the values used in every run, and the code and notebooks deposited with the paper reproduce each analysis (see Resource availability).

### Model

The developing sheet was a square array of neurons, each described by its activity *u_i_*, measured from a resting level and saturating at ±1. Lengths are in units of the array spacing and times in multiples of the time constant τ, and the table of parameters gives every value with its biological equivalent. The activity *u_i_*, adaptation *a_i_* and recurrent input *c_i_* of the neuron at position ***x****_i_* obeyed Equation 1, here with the edge profile and noise included,

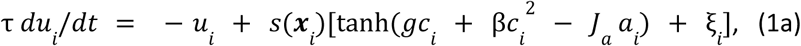

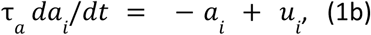

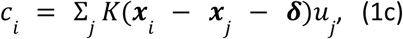

where *j* runs over all neurons, K is the coupling, g the loop gain, β the response asymmetry, ***δ*** the directional bias, s(***x****_i_*) the edge profile and ξ_i_ white noise of strength σ. The strength and time constant of adaptation, J_a_ and τ_a_, combine in the adaptation number m = J_a_τ_a_/τ. The response tanh(gc + βc²) agrees to second order in c with any smooth input–output curve of slope g and curvature 2β at the operating point of the cell. A β of zero therefore places that point at the centre of symmetry of the curve, and a positive β places it nearer threshold. The quadratic form turns over for strongly negative input, below c = −g/(2β), which the input did not reach in propagating hexagonal lattices (Table S2).

Equation 1 was integrated by the Euler–Maruyama method, with a time step of 0.1 τ during pattern formation and learning and 0.2 τ in tests of the learned connectivity. Runs started from weak random activity with no adaptation, and the noise strength σ was 0.02 during pattern formation and learning.

### Sheet and coupling

The sheet had open edges and received no input from beyond the array. An edge profile s(***x***) multiplied the response and the noise of each neuron, rising smoothly from 0 at the rim of the sheet to 1 at M units inside it, and the region where s = 1 is called the full-strength region. Unless stated otherwise, the sheet was a disc whose full-strength region was 200 units in diameter (10.2 wavelengths), with a margin of M = 60 units. Patterns were analysed on the interior, the square inscribed in the full-strength disc. Comparisons of the edge used squares of side 200 units with a margin of 20 units (sharp-edged) or 60 units (soft-edged), and one learning run used a disc 300 units in diameter.

Each neuron excited its near neighbours and inhibited a wider surround through a difference of Gaussians, K(***d***) = [Gₑ(***d***) − Gᵢ(***d***)]/A, with widths σₑ = 3 and σᵢ = 6 units, each normalised so that K summed to zero. The divisor A is the peak modulus of the Fourier transform of Gₑ − Gᵢ, which makes g the loop gain at the critical wavevector, the one that the coupling amplifies most. The directional bias displaced K by ***δ***, which to first order moves a pattern at velocity ***δ***/τ without changing its shape.

### Wavelength and threshold of the pattern

The wavelength of the pattern and the loop gain at which it forms follow from linearising Equation 1 about the uniform state. A Fourier mode of wavenumber k then obeys τ du/dt = (gK^ − 1)u − J_a_a and τ_a_ da/dt = u − a, where K^(k) = Aₑexp(−k²σₑ²/2) − Aᵢexp(−k²σᵢ²/2) is the transform of the coupling for Gaussians of integrated strengths Aₑ and Aᵢ. While Aᵢ/Aₑ < (σₑ/σᵢ)², a quarter for the widths used here, K^ falls monotonically with k, so the sheet amplifies uniform, synchronous activity more than any pattern. Above this ratio, K^ peaks at a finite wavelength. For the values used here (Aᵢ = Aₑ and σᵢ = 2σₑ), this is 3.27σᵢ (19.6 units), which we use as λ throughout. A stationary pattern forms where gK^ = 1 + J_a_, and an oscillation where gK^ = 1 + τ/τ_a_, which requires m > 1. Both first occur at the critical wavevector, where the normalised K^ is 1, so without adaptation the threshold loop gain is 1.

### Propagation

Bands and hexagonal lattices were made to propagate by the directional bias combined with weak adaptation. The main runs used a bias of |***δ***| = 0.1 units, an adaptation number of m = 0.5 (J_a_ = 0.01, τ_a_ = 50 τ) and a loop gain of g = 1.11, which kept the sheet 0.10 above the threshold for a stationary pattern. These settings, the same for both patterns, are called the standard settings. Two earlier settings served as comparisons, one with strong adaptation and the bias (m = 2, g = 1.14 and |***δ***| = 0.05 units) and one with the bias alone (|***δ***| = 0.1 units, g = 1.10). To set the angle between the bias and the lattice, some runs started from an ideal hexagonal lattice in place of noise.

### Pattern measures

Patterns were classed on the interior as bands, a hexagonal lattice or a distorted pattern. Learning runs and settled states were classed from the three strongest peaks of the power spectrum near the wavelength of the coupling, and the pattern map and the onset runs from the shapes of the active regions. The orientation of a lattice was read from the six-fold component of its power spectrum, and the phase of a pattern at a wavevector from the argument of its Fourier coefficient there. Propagation velocity was the displacement between snapshots 50 τ apart, measured by phase correlation. Because phase correlation is unreliable with irregular cell positions or static structure, runs with irregular positions or with feedback during learning used the unwhitened cross-correlation. The angle of propagation was measured from the nearest line of symmetry of the lattice. These lines run every 30°, alternately along its wavevectors and along its rows of bumps, which are the lines of neighbouring active regions.

### Pattern formation

The pattern that forms at each loop gain and response asymmetry was mapped by running the model from noise on the disc for 1,000 τ under the standard settings and classing the final interior (Figure 1B). The map covered 13 loop gains from 0.91 to 4.01 and five values of β from 0 to 1.2, with 10 seeds at each, and was repeated without adaptation or bias. The patterns in Figure 1C were formed on the sharp-edged square at a loop gain of 1.10.

To test whether the patterns depended on the form of the response, tanh(gc + βc² − J_a_a) was replaced by an ordinary sigmoid, tanh(θ + wc − ja) − tanh θ. The offset θ rests the cell at a fraction r₀ of its range, from 0.5 at the middle of the curve to 0.1 near its foot, and w and j keep the loop gain and the strength of adaptation at their values in Equation 1 (Figure S1E).

### Learning

Each neuron learned weights to the 49 × 49 neighbourhood centred on it. With neurons identified by position, so that u(***x***) is the activity of the neuron at ***x*** and W(***x***, ***d***) the weight between it and the neuron at ***x*** + ***d***, the weights followed the covariance rule,

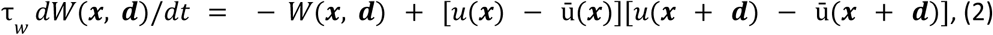

where ū is the running mean activity of each neuron and τ_w_ the plasticity window, the time over which both ū and the weights integrate. The learned connectivity was not fed back onto the activity, except in one control (see Controls on learning).

The translation average W̄(***d***) is the mean of W(***x***, ***d***) over the inner units, the neurons whose whole learning window lay in the full-strength region, and estimates *C*(***d***) of Equation 3. The position-specific share, q = Σ[W(***x***, ***d***) − W̄(***d***)]²/ΣW(***x***, ***d***)², summed over inner units and offsets, is the fraction of the power of the weights that depends on position. It is 0 for a translation-invariant connectivity, 0.5 for static bands and about 0.8 for a static hexagonal lattice.

### Learning runs

In the main runs, 20 band networks (β = 0) and 40 lattice networks (β = 1.2) were learned from noise on the disc for 60,000 τ, under the standard settings with τ_w_ = 15,000 τ (together, the confirmatory settings). The band networks and the first 20 lattice networks form the confirmatory set, whose criteria were fixed before any of them was run (see Quantification and statistical analysis). The further 20 lattice networks were added later and treated in the same way. The confirmatory settings followed an earlier set of 20 networks of each pattern, learned for 30,000 τ with τ_w_ = 10,000 τ, and screens of the bias, the plasticity window and the duration of learning (Table S2).

Because the connectivities of the confirmatory band networks had been lost, all 20 were learned a second time with the same settings and seeds. The original networks supply the count of rings and Figure S3, and the relearned networks supply Figures 2A, 2D and 2E, Table S4, the push and placement tests and the firing maps. Of the relearned networks, 15 were tested against the fixed criteria and two fell short of a ring (Table S4). Networks were learned in batches of five, and a seed reproduces its network exactly only within the same batch on the same machine. Table S1 lists every learning run with its parameters and test results, apart from those stopped early.

### Tests of the learned connectivity

To find which patterns a learned connectivity supported, it was put in place of the coupling of the sheet on which it had been learned, with the same β, a loop gain of 1.10 and no bias or adaptation. Its translation average W̄ was tested in the same way for comparison, after it had been symmetrised to remove a small odd part that would act as a bias. W and W̄ were divided by the same factor, chosen so that W̄ had unit gain at the wavevectors of the pattern, as K had. Activity was settled from random initial states, called starts, and the states reached are called settled states.

#### Settled states

To find whether resting activity filled the attractor evenly, activity was settled from 400 starts and the phase of each settled state was read at the wavevectors of the pattern. Relative occupancy is the fraction of phase bins occupied, divided by the fraction expected if the same number of states fell uniformly.

#### Drag test

A weak wave aligned with the settled bands was added to the input of each neuron and moved through three cycles, after which it was removed (a released drag in the supplement). Tracking gain is the phase change of the bands while the wave moved, divided by that of the wave, taken as the median over starts.

#### Drive test

For lattices the input was a weak lattice at the wavevectors of the settled state, which moved for 6,000 τ in a direction 7° from a wavevector, so that it was not aligned with any line of symmetry. Tracking gain was measured along two wavevectors, and the weaker of the two is reported. Coverage is the number of bins of the phase torus that activity visited, relative to the number visited by the input, and shared coverage is the fraction of the input’s bins that activity also visited. Six lattices started at set angles to the bias were given a shorter drive test, of 2,000 τ. Five had a weaker tracking gain of 0.97 to 1.00, and the sixth, which propagated 2° from a row of bumps, was a ring of lattices (0.40; Figure S3C).

#### Push test

To move a pattern with no input pattern, the presynaptic activity of each neuron was displaced by a small vector ***Δ***, c(***x***) = Σ***_d_*** W(***x***, ***d***)u(***x*** + ***d*** − ***Δ***). A translation-invariant connectivity lets the pattern move at about Δ/τ, as it does under the bias, whereas position-specific structure resists it. The speed of the pattern under W was measured relative to its speed under W̄ for pushes of 0.05 to 0.4 units. A push of 0.05 units moved 11 of the 19 relearned band networks tested at 97% or more of that speed, four at 60% to 82% and four at 3.3% or less, whereas a push of 0.4 units moved all 19 at 86% or more. On the eight confirmatory tori tested, a push of 0.05 units moved the pattern at 40% to 77% of that speed at a median of 32° from the direction of the push, and a push of 0.4 units moved it at 81% to 97%, at a median of 3°.

#### Placement test

Ideal patterns were placed at 64 positions spread evenly over the attractor of a network and run with W or W̄ for 1,000 τ, with the noise used during learning. Drift is the distance, in wavelengths, that the pattern moved from where it had been placed (Figure S5). Activity on two relearned rings drifted towards a few preferred phases, by a median of 0.008 and 0.078 wavelengths in 1,000 τ, and on two confirmatory tori towards a few preferred positions, by 0.27 and 0.42 wavelengths, against 0.015 with their translation averages.

### Sampling the attractor and its topology

The states through which a connectivity lets activity move were sampled without assuming their form. Activity was settled from 100 starts and then pushed for 700 τ by 0.4 units, in a direction drawn at random for each start, which gave 12,100 states per network. A push of this size moved the pattern at more than 80% of its speed under the translation average (see Push test), whereas a push twice as strong also dragged a ring of lattices across its rows (Figure S2).

The states of each network were reduced by principal component analysis. For display, the first six components of 1,500 states were embedded in three dimensions with UMAP^58^, following Gardner et al.^10^. Topology was measured without the embedding, by persistent homology on the first six components of 600 states chosen by farthest-point sampling, computed with ripser.py. The method joins points over increasing distances and records the range of distances over which each loop or cavity lasts. A loop or cavity was counted if it outlasted both the longest feature of its kind in 20 shuffles of the same states and a quarter of the longest loop, the cut of Figure 2D. Its persistence is its length relative to the longest shuffled feature. A torus of k dimensions has k loops and k(k − 1)/2 cavities. Table S4 gives the counts for every network under other settings of the analysis and other sizes of push. It also gives the two-axis mobility of each lattice network, which is 1 when the push moved its pattern freely along both axes and 0 when it moved along one only.

### Firing maps

To simulate how single cells would fire as an animal moved, the push was steered along the path of a simulated animal that foraged for 20,000 τ in a square arena four wavelengths across. Its speed equalled the size of the push, so that a freely moving pattern would give a grid of spacing λ. Four paths were run at pushes of 0.4 to 0.8 units for two tori, two rings of lattices and two networks whose lattice had propagated close to a line of symmetry. For the ring learned from bands, the push was instead applied along the wavevector of the bands, in proportion to the angular velocity of a simulated head, and scaled so that one turn of the head should carry the bands through one cycle.

Activity was recorded from nine cells near the centre of the sheet. The firing map of a cell was its mean activity at each position of the animal, binned and smoothed. Gridness followed Sargolini et al.^59^, ellipticity was the axis ratio of an ellipse fitted to the six peaks of the autocorrelogram nearest the centre. The band score was the fraction of the spectral power of the map at the pattern wavelength that lay within 15° of its strongest orientation, which is 0.31 for an ideal hexagonal grid and 0.92 for ideal bands. At a push of 0.4 units, the fields merged into parallel bands in one ring of lattices (band score 0.70; Figure 2E) but only weakly in the other (0.41, against 0.39 for the torus). Tuning to head direction, or to running direction, was summarised by the length of the mean vector of activity against direction, and a cell was classed as tuned if this length exceeded the 95th percentile of copies of its activity shifted in time. Tracking gains were the singular values of the linear map from the displacement of the animal to that of the pattern. In networks that held the lattice in place along one axis, the lean is the displacement of the pattern along this held axis, less the part that followed the path. The head direction and grid cells of Figure 2E lie at the upper quartile and 90th percentile of vector length and of gridness among the more active half of the cells, and the band cells were chosen for clear maps with directional tuning near the median of their network.

### Conditions for translation invariance

The learned covariance is independent of position only if propagation changes the relative phase of every pair of waves in the pattern. For a pattern u(***x***, t) = U(***x*** − ***v***t) with Fourier components Û(***k***), the time-averaged covariance has Fourier entries C(***k***, ***k***′) = Û(***k***)Û(***k***′)^∗^⟨exp(−i(***k*** − ***k***′)·***v***t)⟩, and is translation-invariant when every entry with ***k*** ≠ ***k***′ vanishes. Because each wave has wavevectors ***k*** and −***k***, this requires ***k***·***v*** ≠ 0 for each wave, which is enough for bands, and (***k*** ± ***k***′)·***v*** ≠ 0 for every two different waves. The three waves of a hexagonal lattice fail in twelve directions, every 30°, because propagation along a wavevector fixes the phase difference of the other two waves and propagation along a row of bumps fixes their sum. A finite plasticity window widens each of these directions to about T_λ_/(2πτ_w_), where T_λ_ is the time for a wavelength to pass a neuron.

A hexagonal lattice that drifts through its own dynamics, as under adaptation, should settle along one of these directions. Because rotation through 60° and reflection leave the lattice unchanged, its drift velocity, z = v_x_ + iv_y_, obeys dz/dt = zp + z̄⁵r, where p and r are real functions of |z|² and Re z⁶. The second term turns the direction θ of drift, with dθ/dt ∝ −|z|⁴ sin 6θ, so steady drift runs along the wavevectors or along the rows of bumps. The bias, which enters at first order in ***δ***, can hold propagation oblique against this weak preference, except near a line of symmetry.

### Controls on learning

Table S2 lists every control with the values tested and its outcome. Controls that changed one parameter of the main runs are not described further.

#### Adaptation

Lattices were learned under strong adaptation with the bias and under adaptation alone. How adaptation turns a lattice was measured without plasticity, on ideal lattices started 0° to 25° from the bias (Figure S6A to S6D). With a bias of 0.05 units, strong adaptation pulled propagation 2° to 6° away from the bias, towards a wavevector, and turned the lattice by 1° to 3°, towards an orientation with a row of bumps along the bias (Figure S6A and S6C). Under weak adaptation the lattices propagated within 0.7° of the bias, and the 20 confirmatory lattices turned by a median of 0.9° over 55,000 τ of learning (Figure S6C and S6D). With the bias alone, lattices turned by at most 0.7° over 60,000 τ (Figure S6B), and bands crossed their stripes at only 0.011 to 0.013 units per τ, against 0.046 to 0.061 when weak adaptation was added.

#### Edge

Lattices were learned on the sharp-edged and soft-edged squares. Standing activity, the part of the pattern that stayed in place during learning, was the time-averaged activity of each neuron less its smooth spatial trend (Figure S6F). The imprint of the edge on the learned connectivity was D = W − W̄, and 78% of its power lay at the √3 harmonic of the lattice (Figure S6G). To find which part of the imprint pinned the pattern, W̄ + αD was given the drag test for α from 0 to 1, with D whole, only near the edge or only further in (Figure S6H). Pinning by the edge at test was measured by the drag test with K or a learned W̄, on sheets whose edges faded over 20 to 100 units (Figure S6I).

#### Direction of propagation

Patterns were moved by the bias alone while its direction was redrawn every 500 or 2,000 τ from a von Mises distribution with a mean resultant length of 0.8 or 0.4. The lower value is about the spread of mouse retinal waves^52^ (Figure S6J to S6M).

#### Learning rule

To test whether the attractors depended on the covariance rule, Equation 2 was replaced by a plain Hebbian rule on firing rates, r = 1 + u, in which each weight followed the running average of r(***x***)r(***x*** + ***d***). The summed input weight of each neuron was then held at zero by subtracting the mean of its weights, or at one by dividing them by their sum. With subtraction, the rule was run on five seeds of each pattern, in the same batches and on the same machines as the networks with which it was compared, so that only the rule differed. By the fixed criteria it gave as many rings and tori as the covariance rule, although two lattices changed class, one in each direction (Table S2). By persistent homology all five band networks were rings under either rule, but two of the four lattice networks classed as tori had the topology of a torus, against three of four under the covariance rule. With division, run on one seed, the learned connectivity supported no pattern.

#### Irregular cell positions

Each neuron was displaced from the array by a Gaussian vector of standard deviation 0.1 or 0.2 units, so that the coupling differed between neurons. The excitatory and inhibitory weights onto each neuron were normalised, and its excitability adapted slowly to hold its mean activity at that of the sheet (Figure S7). These networks were tested without this adaptation and classed by topology alone. The lattices propagated at 25° to 34° from the x axis, against 14° on the regular array, where the bias pointed 13° from that axis, and the learned connectivity inherited part of the irregularity (Figure S7C; Table S1).

#### Feedback during learning

The connectivity learned so far supplied a fraction of the recurrent input, which rose to a tenth early in learning (Figure S6N and S6O). With this feedback the lattice propagated slowly, near a line of symmetry, and in one network it stopped.

#### Stationary patterns

Lattices that formed without adaptation or bias, and so stood still, were learned in the same way. Activity was then settled from 100 starts under the learned connectivity, and each settled state was compared with the pattern that had been learned. All 100 settled close to that pattern (correlation 0.89 to 0.90), so the learned connectivity held a single point attractor.

### Complexity and onset of the pattern

#### Dimension of the attractor

The dimension of the attractor is set by the rank of the pattern, the number of its wavevectors that are independent over the integers. A translation-invariant connectivity built from the autocorrelation of a pattern supports all the translates of that pattern, which form a torus whose dimension is the rank^61^. A periodic pattern on a two-dimensional sheet has rank at most two, so bands, of rank one, give a ring and no periodic pattern gives more than a torus. The limit holds only for periodic patterns, because a twelvefold quasipattern, of rank four, could give a four-dimensional torus.

#### Other starting states

Whether the sheet could hold a pattern more complex than a lattice was tested by running the disc for 1,500 τ without plasticity, adaptation or bias. Runs started from noise, bands, a hexagonal lattice, squares, a twelvefold quasipattern or eight waves at random angles, at five loop gains from 1.02 to 1.6 and four values of β (Figure S8A to S8D). The complexity of each final state was measured by counting waves in windows about three wavelengths across, where a wave is a peak of the local power spectrum with at least 0.3 of the power of the strongest. The count is one for ideal bands, two for squares, three for a lattice and four or five for a twelvefold quasipattern, and a state was classed as a quasipattern if at least half of its windows held four or more waves. With thresholds from 0.1 to 0.6 in place of 0.3, 81% to 95% of the windows of Figure 3B held one or three waves. Final states were also classed by shape, as bands, as a two-dimensional pattern that was hexagonal, square or disordered, or as a mixture of the two (Figure S8B).

#### Two length scales

To test a pattern of rank above two, the sheet was given a coupling whose transform had two rings of equal height, at wavelengths of 19.6 and 10.15 units, a ratio that lets waves lock into a twelvefold quasipattern (Figure S8F). Noise and ideal quasipatterns were run at rest for 1,500 τ, at loop gains of 1.02, 1.05 and 1.1 and β of 0, 0.3 and 1.2, and while propagating, and were classed by the wave count (Figure S8G to S8L). With β = 0, some ideal quasipatterns persisted at every loop gain, but by 3,000 τ only one of two at a loop gain of 1.02, and none at the higher gains, still met the criterion. With β = 1.2 none persisted, and with β = 0.3 only those at a loop gain of 1.02 did (Figure S8L). This was also the only condition in which noise formed quasipatterns, in seven of eight runs (Figure S8K). None of 24 starts persisted on square sheets, and of the nine ideal and 11 noise starts that propagated for 3,000 τ under the standard settings, only the three ideal ones at β = 0.3 and a loop gain of 1.02 kept a quasipattern.

#### Three dimensions

Whether a three-dimensional pattern persists while propagating was tested in open cylinders six or ten wavelengths across. An ideal body-centred cubic lattice was run at rest and with a bias, and was scored by its correlation with the ideal lattice (Figure S8E). At rest for 8,000 τ the lattice held just above threshold (correlation 0.88 to 0.91 at loop gains of 1.03 and 1.05) but decayed at 1.10 into columns, a hexagonal lattice extended through the third dimension. With a bias, all but one of 19 conditions ended as columns or as a patchwork of regions. The lattice was also lost when moved along a [100] or a [111] axis and in the cylinder ten wavelengths across, and it did not form from noise at rest when loop gain was raised from 0.9 to 1.05 over 4,000 τ. One connectivity was learned from such a lattice, and its translation average, tested from 160 starts, supported only lamellae, the equivalent of bands in three dimensions.

#### Onset

Loop gain was raised linearly through threshold and then lowered again, without adaptation or bias, at the rates given in Table S2 (Figure 3C). Onset is the loop gain at which the standard deviation of the interior first exceeded 0.1. The hexagonal lattice appeared nearer to the linear threshold on slower ramps, at a median loop gain of 1.040 on the ramp of 600 τ and at 1.014 and 1.001 on ramps four and sixteen times slower. To test for hysteresis, lattices formed at a loop gain of 1.20 were lowered to 0.98 and held there, and were compared with runs started from noise at 0.98.

#### Phase map

Attractor phase was mapped across the sheet by holding activity in turn at each of 12 × 12 phases of a learned torus, with a weak input over the centre of the sheet, and recording every cell. The preferred phase of a cell at each of the three waves of the lattice is the argument of the corresponding Fourier mode of its activity over the 12 × 12 phases. The phase similarity of two cells is the mean over the three waves of the cosine of the difference between their preferred phases, and was averaged over pairs of cells in bins of distance. Maps were made of three learned tori and, at 24 phases of a single wave, of two learned rings. The angular structure of a map is the variation of phase similarity with the direction of displacement at the trough of the profile. The maps of the tori followed the profile expected of a periodic map (see Predicted profile), with a trough of −0.39 to −0.40 at 0.63 wavelengths and a recovery of +0.29 at 1.13 (Figure 4B), as did the banded maps of the rings, with −0.40 at about 0.63 and +0.31 at 1.09. At the trough, the two-fold component of the angular structure of the rings was 7.9 and 8.4 times the six-fold component, a ratio that is 8.0 for ideal bands and was at most 0.5 for the tori.

### Comparison with published data

#### Predicted profile

In a periodic map the phase of a cell at a wave of wavevector ***k*** is ***k***·***x*** plus a constant, so the phase similarity of two cells separated by ***r*** is cos(***k***·***r***). Averaged over the directions of ***r***, this is a Bessel function, J₀(2πr/λ), the same for hexagonal and banded maps, with its first trough at 0.61λ and its next peak at 1.12λ. Displaced cell bodies, noise in the measured phases and cells with random phases lower this profile without changing its shape (Figure S9B).

#### Forward models

Each published curve was fitted by simulating what the study had measured on a periodic map of wavelength λ, in which a fraction of the cells had random phases, so that the wavelength and the amplitude of the map were the two fitted parameters. Heys et al.^62^ measured the correlation between the activity of pairs of grid cells along a virtual track. The track of each simulated cell was a slice through a hexagonal grid of firing fields, with calcium events, imaging fields and traversals matched to those that they reported. Gu et al.^63^ measured the distance between the phases of pairs of grid cells, estimating each phase from one-dimensional slices through the grid. Their estimate was simulated to the accuracy that they reported, with numbers of fields, cells and pairs close to those published, and their modules of smallest and next-larger grid spacing were fitted separately. Errors were taken from the spread between simulated data sets, and intervals for λ from the profile χ². The curve of Heys et al. gave λ = 202 µm (95% interval 176 to 236 µm; χ² of 1.3 for 6 degrees of freedom), and the correlation of 0.167 that they reported at 20 to 50 µm required a fraction of random phases of about 0.53. The modules of smallest grid spacing of Gu et al. gave λ = 218 µm (204 to 234 µm; χ² of 49 for 14 degrees of freedom) and an amplitude of 0.20, and their modules of next-larger grid spacing gave λ = 180 µm (168 to 192 µm; χ² of 22 for 11 degrees of freedom) and an amplitude of 0.30. With errors scaled by the square root of χ² per degree of freedom, these two intervals widened to 190 to 252 µm and 162 to 200 µm. A wavelength shared by the three curves was also fitted (Figure 4E). The wavelength of the next-larger modules was the shorter in all 17 variants of the analysis, and a common wavelength for the two sets of modules was rejected in 10 of them (simulated P = 0.04 with scaled errors).

#### Accounts without periodicity

Each curve was also fitted with maps that do not repeat, because local clustering alone might account for it. The forward models were otherwise unchanged, so the accounts differed only in the expected similarity c(r) of two cells at distance r. The periodic map had c = J₀(2πr/λ), no map had c = 0, the smooth fall-off had c = exp(−r²/2ξ²), and the surround without recovery had c = [4exp(−2r²/b²) − exp(−r²/2b²)]/3, a Mexican hat in which similarity falls below chance and never returns above it. The accounts were compared in pairs by parametric bootstrap, with 1,000 data sets simulated under each account at its best fit and fitted as the real curve was. P is the fraction of data sets simulated under one account that favoured the other at least as strongly as the real curve did, so that a small P rejects the account that was simulated. Differences in χ² were divided by a misfit scale, s², the χ² per degree of freedom of the best account for that curve, or 1 where that was smaller, and were summed over the three curves for the joint test. The fitted widths were 29 to 35 µm for the smooth fall-off (ξ) and 75 to 77 µm for the surround (b). All three curves rejected the account with no map (P ≤ 0.03). The curve of Heys et al. also rejected the smooth fall-off in favour of the periodic map (P = 0.03), but did not distinguish the periodic map from the surround (P = 0.13 for the surround and 0.33 for the periodic map), and simulated data sets of its size separated the two in only 39% to 52% of cases. The smallest modules of Gu et al. rejected the periodic map in favour of the surround (P = 0.002) and the smooth fall-off (P = 0.001), whereas their next-larger modules rejected both in favour of the periodic map (P = 0.04 and 0.01). No account fitted either of these two curves within the spread of its own simulated data sets (P ≤ 0.02). Jointly, the three curves did not reject the periodic map in favour of the surround or the smooth fall-off (P = 0.09 and 0.07), although the two curves of Gu et al. come from one study and are not fully independent. Sharing one wavelength between the three curves raised the summed misfit by 5.5 for two fewer parameters, whereas the surround and the smooth fall-off kept their fit with a shared width. In Figure 4C the three curves were given equal weight, because the error bars of the two curves of Gu et al. understate their spread, and over the eight bins χ² was 3.8 for the periodic map and 12.0 for the surround. With inverse-variance weights, which gave the smallest modules of Gu et al. 60% of the weight, the surround fitted better than the periodic map (χ² of 11.0 against 15.9).

#### Lattice of phase clusters

Gu et al. also reported the spacing of clusters of cells with similar phase. Their cluster analysis was repeated, following their Methods, on simulated maps of the fitted wavelength and amplitude (Figure S9A). Read as the same-phase spacing of a periodic map, 2λ/√3, their spacings imply λ of 54 to 202 µm, and 79 µm for the smallest modules, although their own distance curve rejects λ of 80 and 100 µm (Δχ² of 11 and 13 with scaled errors). On the simulated maps, the grid score of the cluster analysis did not exceed its phase-permutation null (mean z of −0.3 to 0.5, against about 1.5 to 2 in the data of Gu et al., read by eye), the spacing that it returned did not depend on λ, and the increase of their spacings with grid spacing was not reproduced with one wavelength for all modules.

#### Angular structure

Bands and lattices give the same radial profile, so two tests were designed to tell them apart by the direction of the displacement between cells. For bands, similarity varies with direction at even harmonics, whereas for a lattice the harmonics of the three waves cancel except at multiples of six. The two-fold test used the second harmonic in a trough shell (0.45 to 0.75λ), and the six-fold test the sixth harmonic, less the second and fourth, in a recovery shell (0.95 to 1.25λ). The power of both tests was assessed on simulated data at the sampling of each study (Figure S9C). At a false-positive rate of 0.05, power was 0.71 for the two-fold test and 0.81 for the six-fold test with the sampling of Gu et al., and 0.23 and 0.19 with that of Heys et al. Straining the map lowered the power of the six-fold test to 0.04 at an axis ratio of 1.5 and raised the false-positive rate of the two-fold test to 0.15 at a ratio of 2.

#### Width of inhibition

The wavelength implied by anatomy was estimated from the distance beyond which parvalbumin-positive inhibition onto excitatory cells in layer 2 dropped off, taken as 100 µm^64^. For a Gaussian fall-off of width σᵢ, taking 100 µm as the half-maximum gives σᵢ = 85 µm and λ = 3.27σᵢ = 278 µm, and taking it as the 10% point gives σᵢ = 47 µm and λ = 152 µm.

#### Re-plotted data

Published curves were read from the vector graphics of the published figures.

## Use of AI tools

Generative AI coding agents (Claude, Anthropic) wrote and ran the simulation and analysis code under the direction of the authors, who specified the model, the analyses, and the criteria fixed in advance, and checked the code and its outputs.

## QUANTIFICATION AND STATISTICAL ANALYSIS

The unit of replication was the learning run, one network per seed, and the starts within a test were not treated as replicates. The criteria that classed the confirmatory set were written and hashed on 17 October 2026, before any of its networks had run (PRESPECIFIED_CRITERIA_L15.md). A band network was classed as a ring if its tracking gain in the drag test was at least 0.85 and the relative occupancy of its settled states at least 0.8, as pinned if the gain was below 0.5 or the occupancy below 0.3, and as intermediate otherwise. A lattice network was classed as a torus if its weaker tracking gain in the drive test was at least 0.9 and its coverage relative to the input at least 0.8, as a ring of lattices if that gain was below 0.5, and as intermediate otherwise. Shared coverage of at least 0.8 was fixed as a second reading for tori. One prediction was also fixed in advance, that a lattice network would be a torus if, and only if, q was at most 0.006 (Figure S5F). The prediction held for 18 of the 20 confirmatory lattice networks, 15 of the 20 further lattice networks and 12 of the 20 lattice networks of the earlier set.

The topology analysis and its cut, the size of the push that sampled the attractors, the further lattices and the relearned band networks were not fixed in advance. The angle of propagation to the nearest line of symmetry, used to account for the failures, was examined after the outcomes were known. Of the 15 confirmatory lattices that propagated more than 3.5° from every line, only one was not a torus, and it missed the tracking criterion by 0.0004. All confirmatory networks ran for 60,000 τ, with no stopping or exclusion that depended on the data. W was compared with W̄ by the two-sided Wilcoxon signed-rank test on tracking gains paired within seeds, with a bootstrap 95% interval on the median difference. In the drag test on the 20 original confirmatory band networks, the median tracking gain was 0.899 with W and 0.903 with W̄ (median difference −0.004, 95% interval −0.005 to −0.003, P = 0.0002; Figure S3B). The two that were not rings tracked as closely but settled at fewer phases (Table S1). In the drive test on the 20 confirmatory lattice networks, the median difference was −0.002 (95% interval −0.048 to 0.001, P = 0.08), and for the 14 tori the median weaker tracking gain was 0.995 with W (range 0.987 to 0.998) and 0.997 with W̄ (Figures S3B and S3D). Proportions are given with Wilson 95% intervals. Other runs had one to six seeds per condition and were not tested statistically.

## Supplemental information

Document S1. Figures S1–S9 and Tables S2 and S3. Tables S1 and S4. Excel file listing the learning runs on the open sheet reported here (Table S1) and the topology of the 60 learned networks of Figure 2D (Table S4).

## Acknowledgments

This work was supported by a BBSRC Standard Research Grant (C.B.) and an MRC Research Grant (C.B. and S.S.).

## Author contributions

Conceptualization, C.B., W.d.C., and S.S.; Methodology, C.B.; Software, C.B.; Formal Analysis, C.B.; Validation, W.d.C. and S.S.; Investigation, C.B.; Visualization, C.B.; Writing – Original Draft, C.B.; Writing – Review & Editing, C.B., W.d.C., and S.S.; Funding Acquisition, C.B.

## Declaration of generative AI and AI-assisted technologies

During the preparation of this work the authors used generative AI tools (Claude, Anthropic) to write and run simulation and analysis code, to search, verify, and summarise the literature, to give feedback on methodology and interpretation, and to draft and edit the text and figure legends. The authors reviewed all AI-assisted work and take full responsibility for the content of the publication.

---

**Figure S1.**
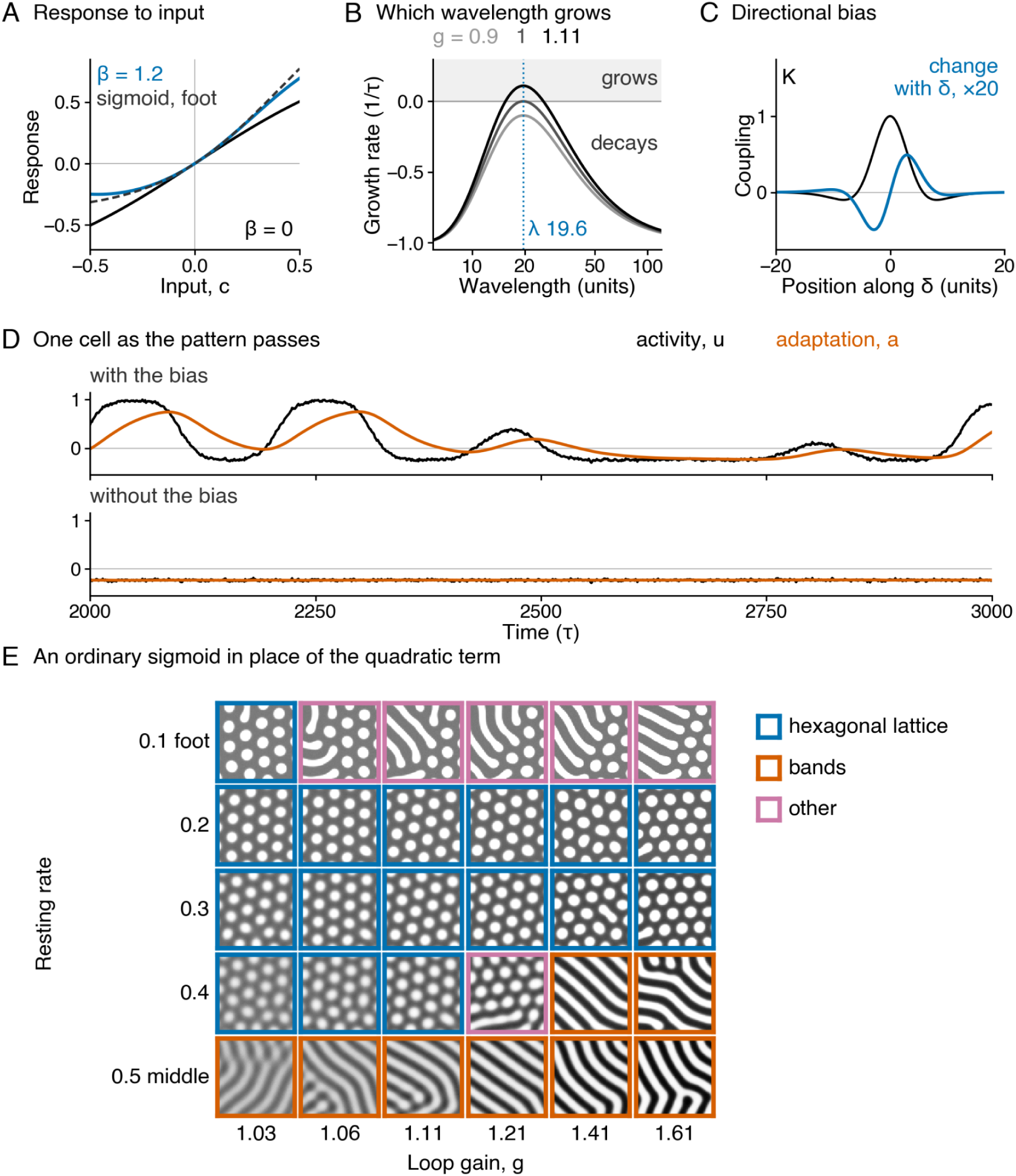
The terms of the model, and an ordinary sigmoid that forms the same patterns, related to Figure 1. (A) Response to recurrent input, c, for β = 0 (black), β = 1.2 (blue; turning over below c = −g/2β), and an ordinary sigmoid resting at 20% of its range (dashed), all with slope g = 1.11 at rest. (B) Growth rate of a weak periodic pattern, gK̂(k) − 1 per τ, against wavelength at loop gains of 0.9, 1, and 1.11 without adaptation; dotted, the fastest-growing wavelength, 19.6 units or 3.27 σᵢ. (C) Cross-section of the coupling, K, along ***δ*** (black), and the change made by δ = 0.1 units (blue, ×20). (D) Activity (black) and adaptation (vermilion) of the central cell from 2,000 to 3,000 τ under the standard settings (hexagonal lattice), with the bias (top) and, from the same start and noise, without it (bottom); activity rose and fell only as the lattice passed, so no cell oscillated on its own. (E) As Figure 1B, with an ordinary sigmoid in place of tanh(gc + βc²), cells resting at a fraction of its range from 0.5 (middle) to 0.1 (foot), and the loop gain held at g; nearer the foot, a hexagonal lattice formed at g = 1.03 in all 10 seeds (Table S2).

**Figure S2.**
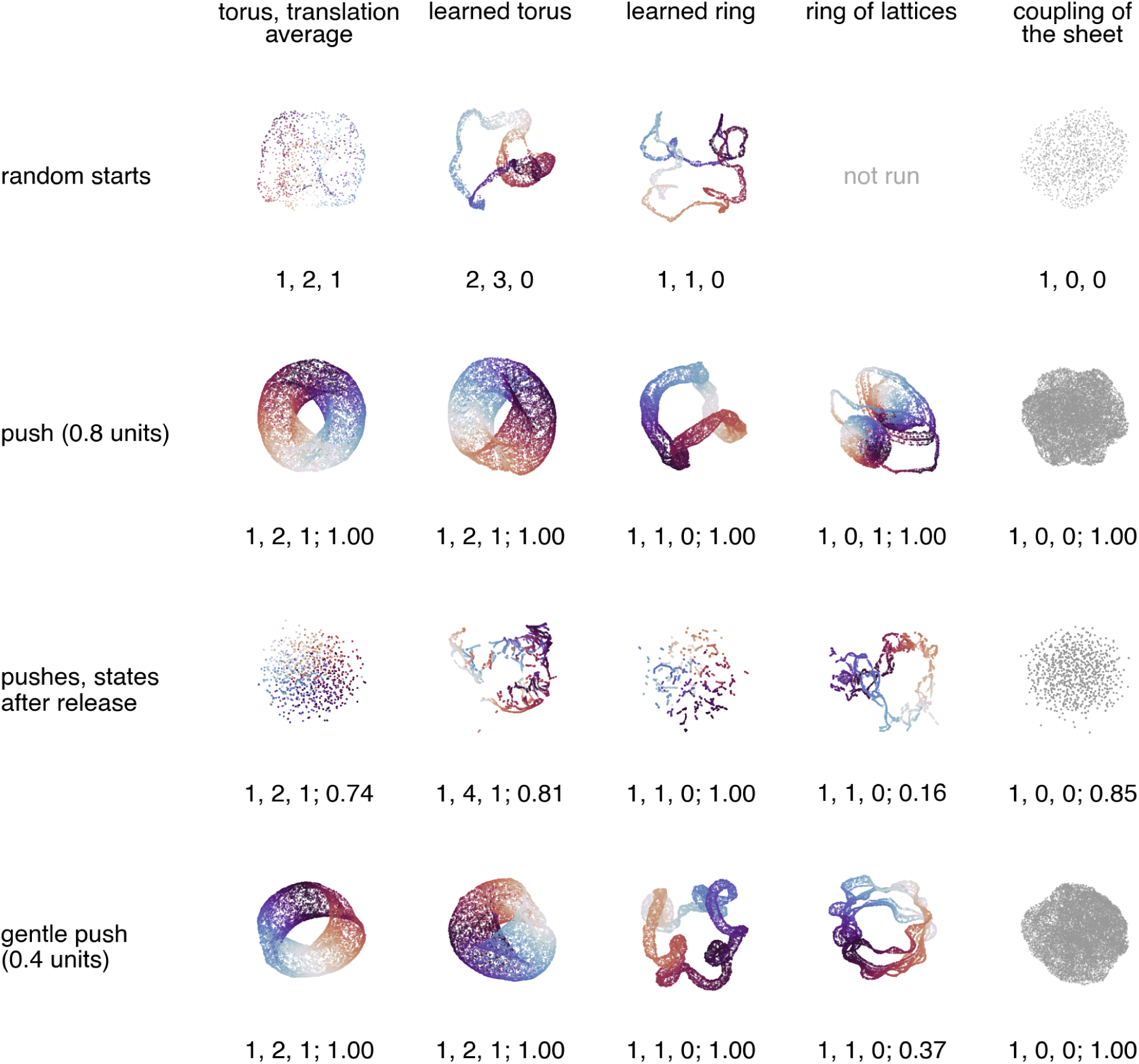
Sampling an attractor fairly requires moving activity across it, gently, related to Figure 2. Rows, random starts alone (1,000 to 4,000 settled states), a push of 0.8 units in a random direction per start, the same push released every 60 τ (states 30 to 60 τ after each release), and the gentle push of Figure 2 (0.4 units). Columns, the translation average of a learned torus (a torus by construction), the learned torus, the learned band ring, the ring of lattices, and the coupling of the sheet (no low-dimensional attractor). Each panel, UMAP embedding coloured by phase as in Figure 2B, with Betti numbers and coverage of the phase torus or circle. Random starts left much of the pinned torus unvisited, the strong push dragged the ring of lattices across its rows, and release left gaps that read as extra loops, whereas the gentle push gave a torus in the first two columns and a ring in the next two; for networks between the classes the outcome depended on the push (Table S4).

**Figure S3.**
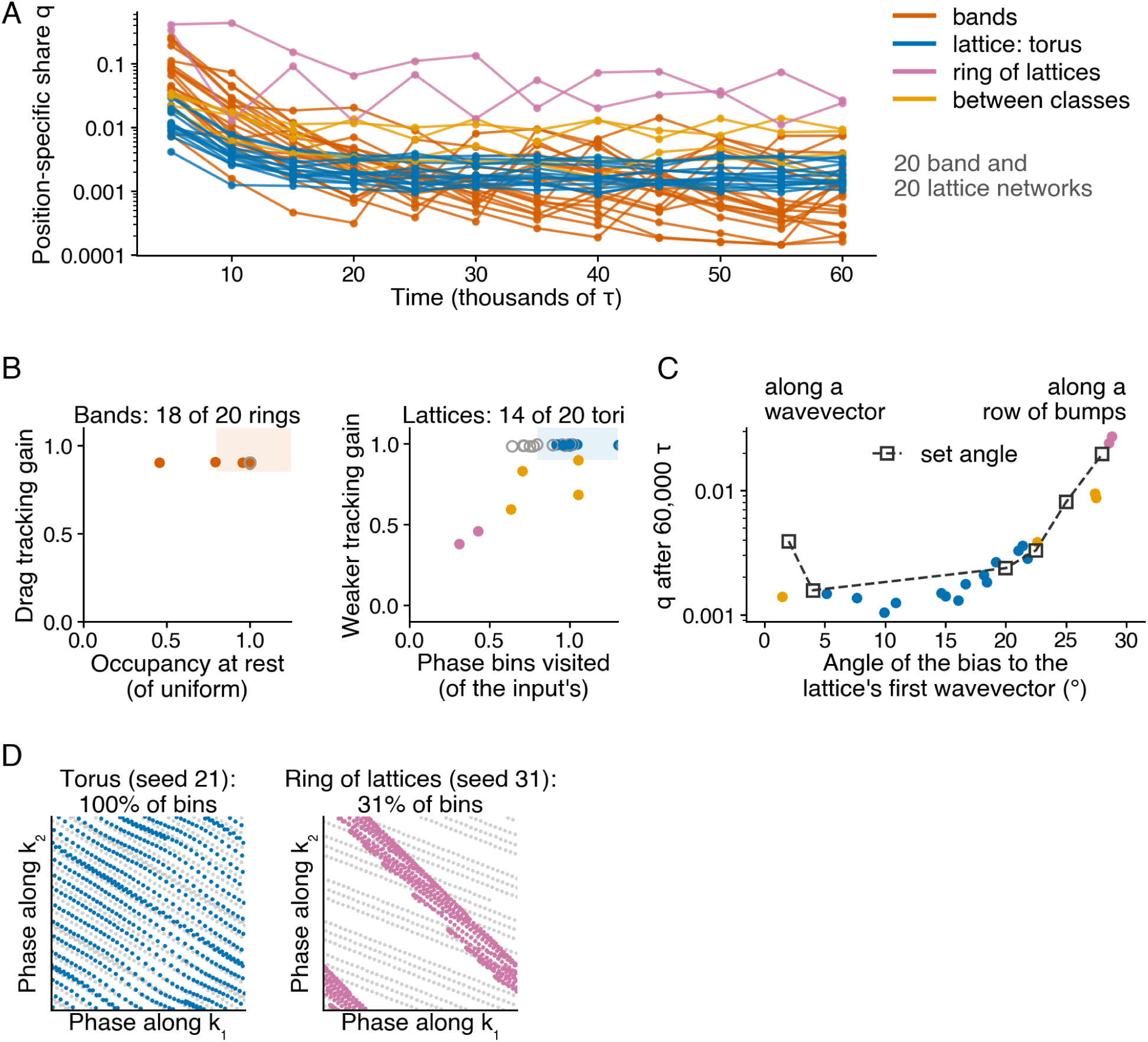
Under the fixed criteria, most bands learned rings and most obliquely propagating lattices learned tori, related to Figure 2. (A) Position-specific share q against time for the 20 band and 20 lattice networks of the confirmatory set (bands, vermilion; lattices coloured by outcome). (B) The fixed criteria for bands (left; drag tracking gain against relative occupancy at rest) and hexagonal lattices (right; weaker tracking gain against phase bins visited relative to the input). Filled, learned connectivity (colours as in A); open grey, translation average; shaded, ring (left) or torus (right). (C) Final q against the angle between the bias and the first wavevector of the lattice (0°, along a wavevector; 30°, along a row of bumps) for the 20 confirmatory lattices (filled, coloured by outcome; further lattices in Tables S1 and S4) and lattices started at set angles (open squares). (D) Phases visited when the moving input drove a torus (left) and a ring of lattices (right); grey, their translation averages.

**Figure S4.**
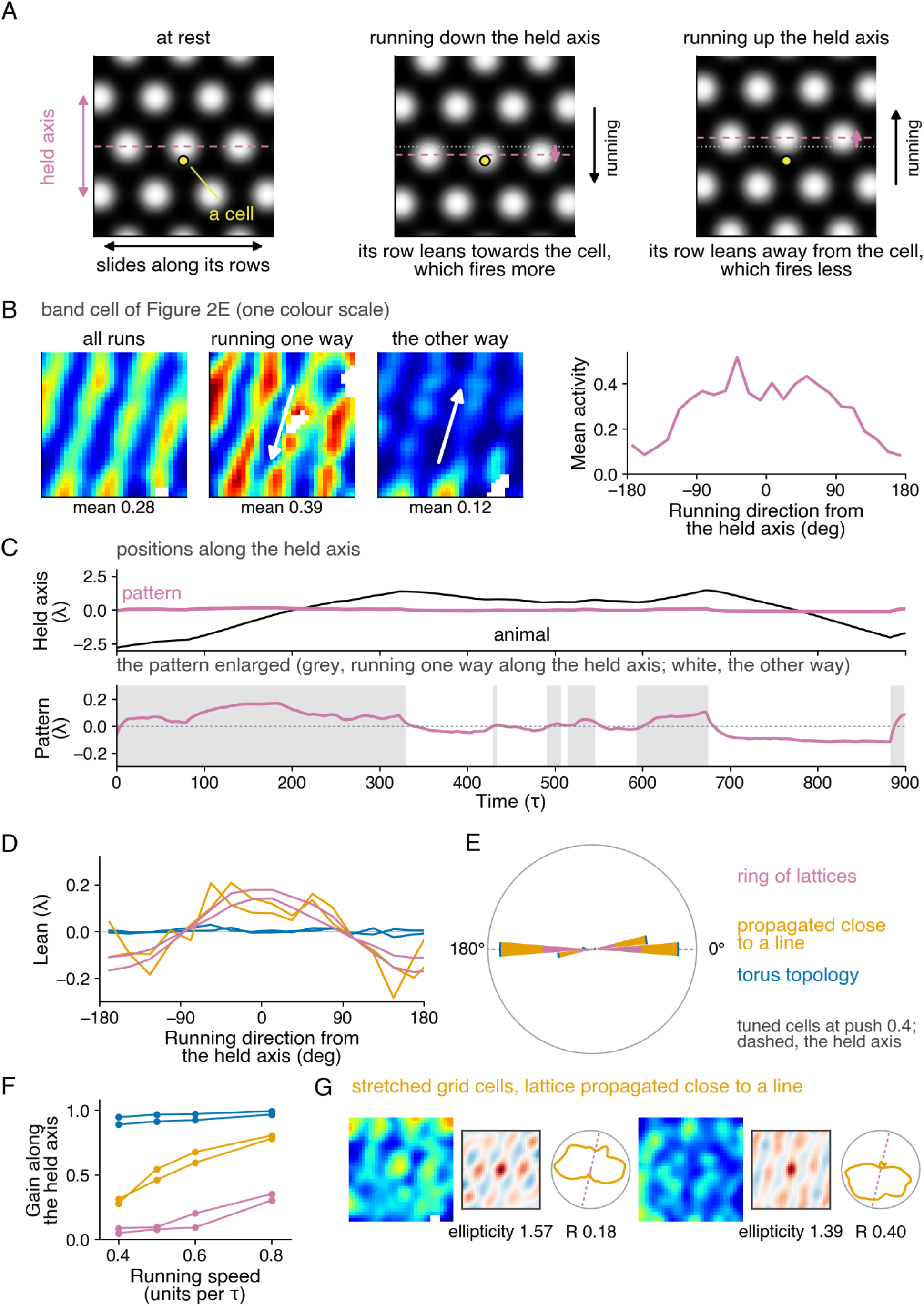
Pushed along the held axis, the pattern leans, so cells are tuned to running direction, related to Figure 2. (A) Schematic of the pattern leaning towards or away from a cell (yellow), which then fires more or less, as the animal runs along the held axis (lean drawn at 0.18 wavelengths; dotted line, the row at rest). (B) The band cell of Figure 2E, with rate maps from all runs and from runs within 60° of each direction along the held axis (arrows, running direction), and mean activity against running direction (15° bins). (C) Positions of the animal (black) and of the pattern (pink) along the held axis over 900 τ of the same run (top), and the pattern enlarged (bottom). Over the run of 20,000 τ the animal ranged over 4.93 wavelengths along this axis and the pattern over 0.32, leaning about 0.1 wavelengths in the running direction (correlation of its raw position with the running velocity smoothed over 21 τ, 0.97), whereas along its rows the pattern followed the animal (gain 0.99). (D) Lean along the held axis (net of the part that followed the path and of its trend) against running direction, for two networks with the topology of a torus (blue; along the axis each followed less well), two whose lattice propagated close to a line of symmetry (orange), and two rings of lattices (pink), averaged over four paths at a push of 0.4 units; cosine amplitude 0.12 to 0.18 wavelengths in the four networks that hold the lattice along one axis and at most 0.01 in the other two. (E) Preferred running direction of every tuned cell (STAR Methods) from the held axis (0° and 180°, the two directions along it; 10° bins, stacked; colours as in D); 69 of 72 cells were tuned in the rings of lattices, 67 of 72 in the networks that propagated close to a line, and 13 of 72 in those with the topology of a torus. (F) Tracking gain along the held axis against running speed (median of four paths) for each network; along the other axis it was 0.98 to 1.02. (G) Two cells near the median ellipticity and band score of a network whose lattice propagated close to a line of symmetry, shown as in Figure 2E (dashed, the held axis). Its connectivity held the lattice less firmly (gain 0.28 along the held axis), so its cells fired in stretched grids (ellipticity 1.59) with weaker tuning to running direction (vector length 0.28 and 0.31 in the two such networks, against 0.34 in the rings of lattices; all medians of 36 cells).

**Figure S5.**
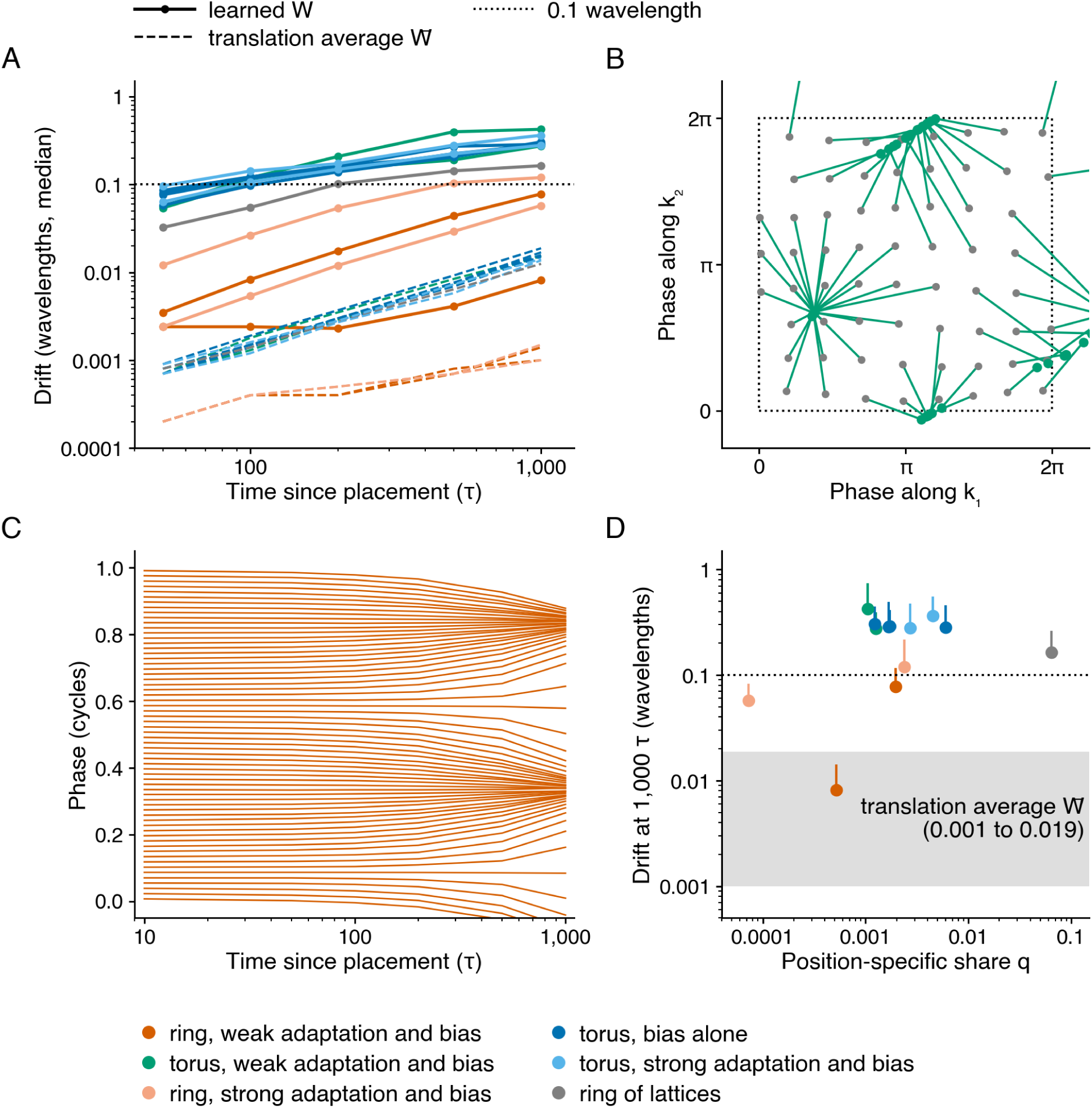
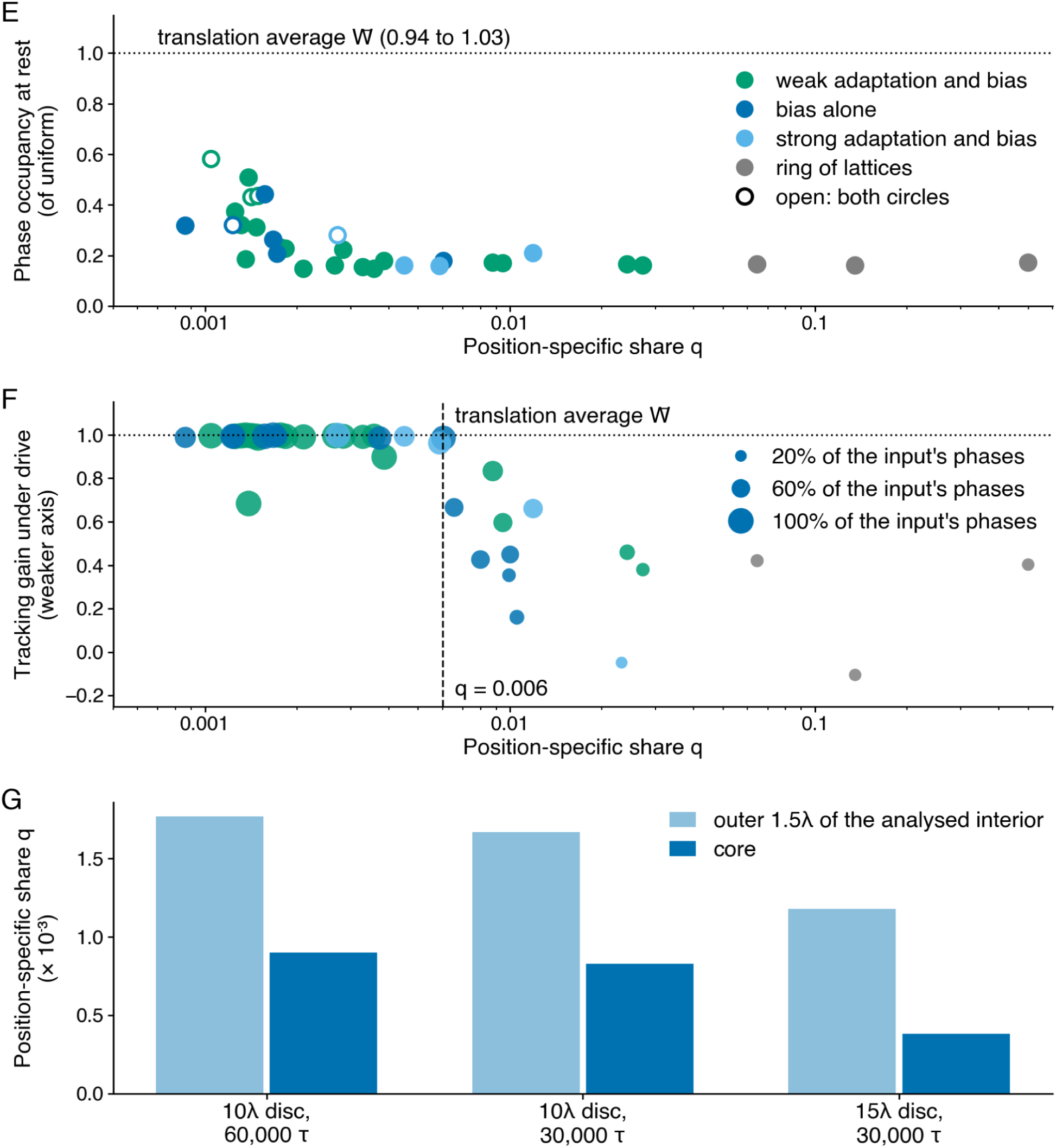
Learned attractors are weakly pinned, and q largely predicts which lattices follow a moving input, related to Figure 2. (A) Drift from the placed position (median of 64 placements, in wavelengths) against time under the learned connectivity W (solid) and its translation average W̄ (dashed), for rings and tori learned with weak adaptation and the bias (vermilion and green), earlier ones learned with strong adaptation and the bias or with the bias alone, and a ring of lattices (grey); dotted line, 0.1 wavelength. (B) A torus of the confirmatory set (seed 21), with the phases of each placement at 10 τ (grey) and their displacement to 1,000 τ (green). (C) A ring relearned with the confirmatory settings (seed 22), with the phase of each placement against time. (D) Drift at 1,000 τ against q (median; bar to the 90th percentile); grey band, the range for the translation averages. (E) Relative occupancy of 400 settled states against q for lattices learned with weak adaptation and the bias (green; confirmatory set), the bias alone (dark blue), or strong adaptation and the bias (light blue), and for rings of lattices (grey); open symbols, settled phases that held both circles of the torus. Translation averages occupied 0.94 to 1.03 of uniform, although those learned with strong adaptation and the bias from 10° to 25° settled mostly into bands or distorted patterns. (F) Weaker tracking gain under a moving lattice input against q for the networks of E, those whose direction of propagation varied (Figure S6J to S6M; dark blue), and one learned with strong adaptation, the bias, and a short plasticity window (τw = 3,000 τ; light blue, q 0.023); marker area, phase bins visited relative to the input; dashed line, q = 0.006. Every earlier network with q up to 0.006 followed the input on both circles (weaker gain 0.96 or more), and every one with q of 0.0065 or more slipped (0.67 or less), a threshold fixed before the first 20-seed set was tested (STAR Methods). (G) q within 1.5 wavelengths of the edge of the inner square and in its core, for lattices moved by the bias alone from noise on a 10-wavelength disc or started 15° from the bias on 10-wavelength and 15-wavelength discs (Table S1).

**Figure S6.**
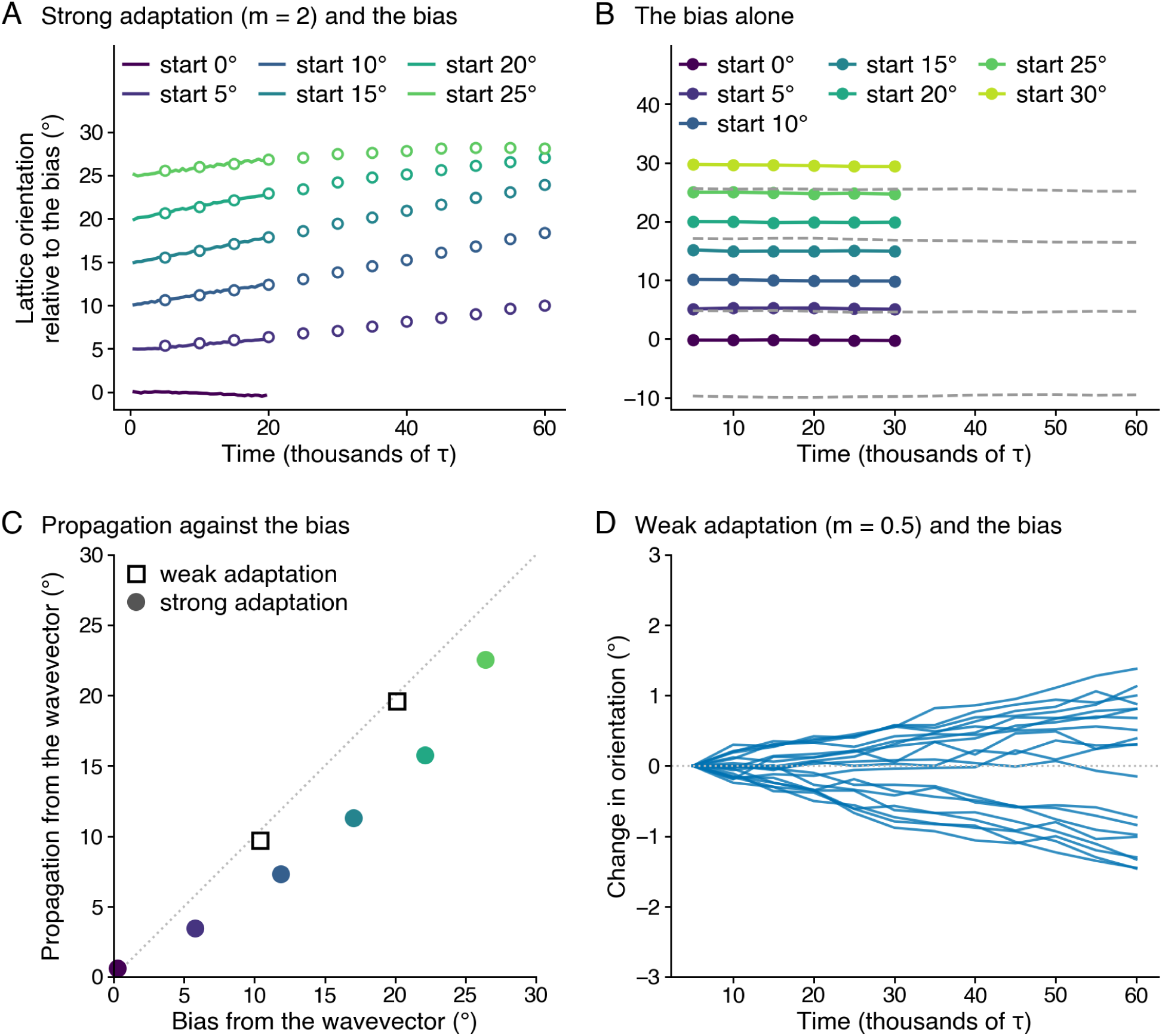
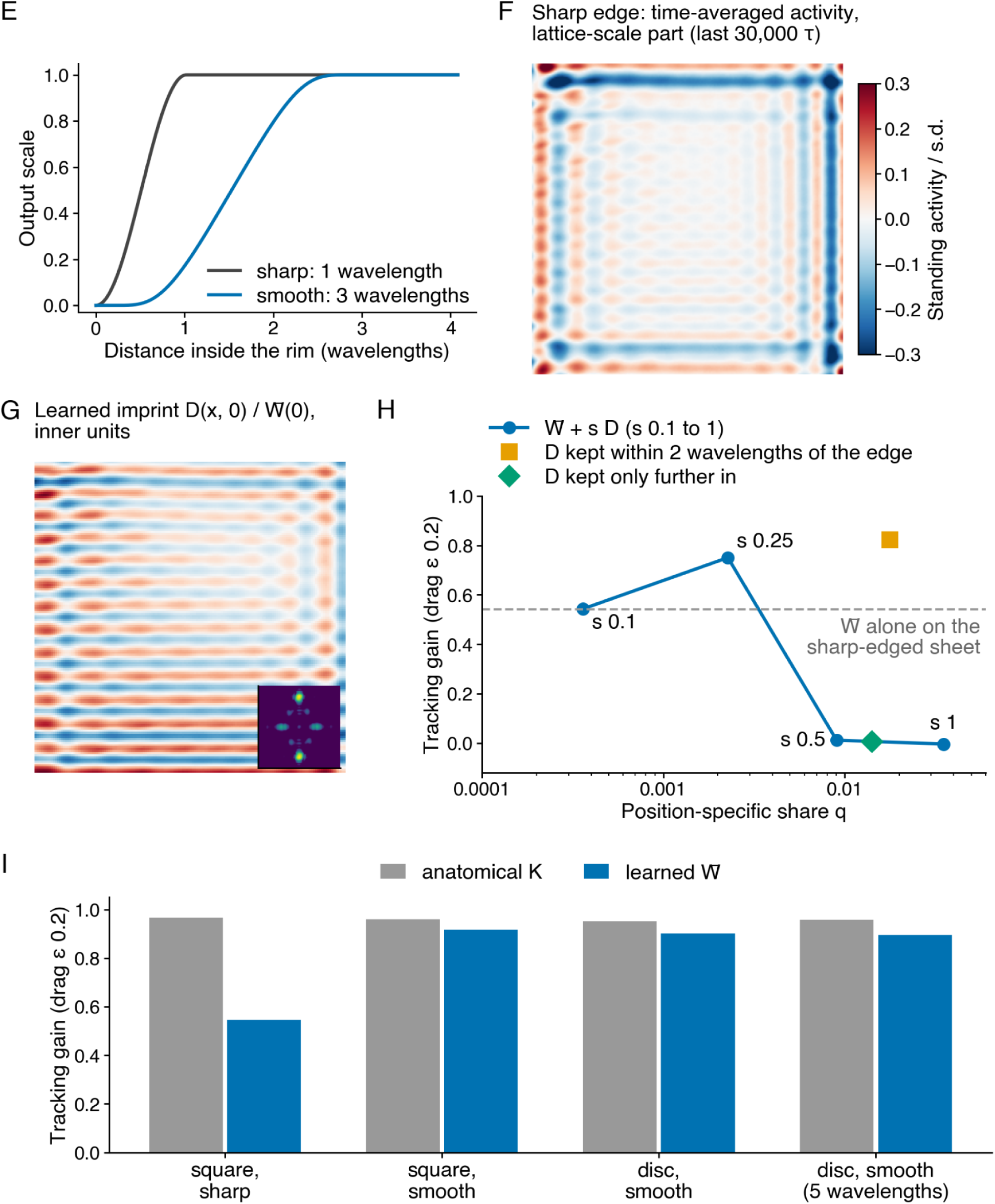
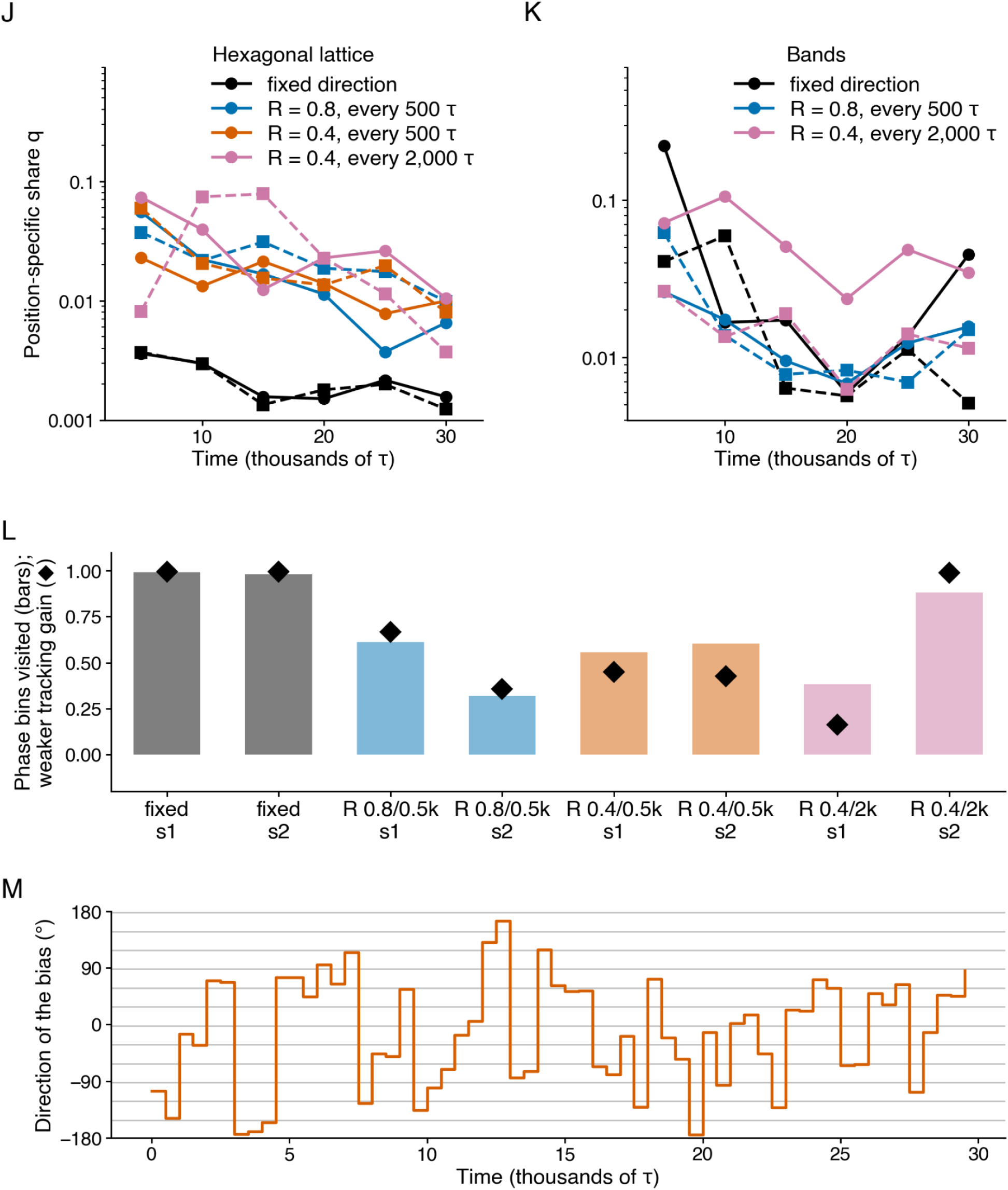
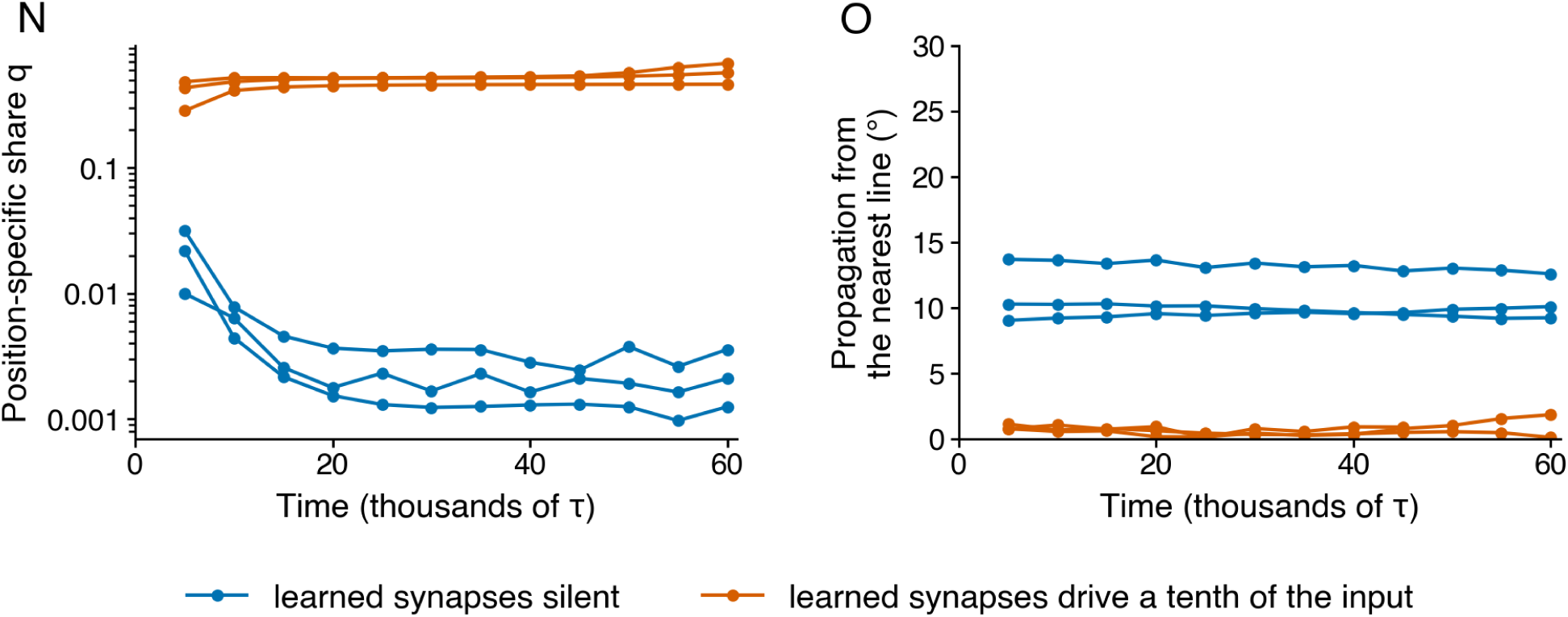
Learning needs weak adaptation, a fading edge, a consistent direction of propagation, and silent synapses, related to Figure 2. (A) Orientation of the lattice relative to the bias against time under strong adaptation and the bias (lines, 20,000 τ without plasticity; circles, learning runs). (B) As A for learning runs with the bias alone, and four lattices formed from noise (grey dashed). (C) Direction of propagation against direction of the bias, both from the nearest wavevector (median over the second half of the runs in A; circles, strong adaptation; below the diagonal, pulled towards the wavevector), and for weak adaptation with the bias, lattices started 10° and 20° from it (squares; 20,000 τ without plasticity). (D) Change in orientation of the confirmatory lattices during learning. (E) Edge profiles, a raised cosine over one wavelength (sharp) and an infinitely differentiable step over three (smooth). (F) Lattice-scale part of the time-averaged activity of each unit over the last 30,000 τ of learning on the sharp-edged square (strong adaptation and the bias), relative to the standard deviation of the pattern. (G) The learned imprint at zero offset over the inner units, with stripes parallel to two edges at the √3 harmonic of the lattice, and its power spectrum (inset). (H) Tracking gain of a released drag against q of the translation average plus a scaled imprint, with the imprint kept only near the edge (square) or only further in (diamond); dashed line, the translation average alone. (I) Tracking gain of the coupling of the sheet itself (grey) and of the learned translation average (blue) on sharp and smooth squares and smooth discs. (J) q against time for lattices moved by the bias alone and started 15° from its mean direction, which was fixed or redrawn from a von Mises distribution of mean resultant length R (as keyed; circles and solid lines, seed 1; squares and dashed lines, seed 2). (K) The same for bands from noise. (L) Share of phase bins visited (bars) and weaker tracking gain (diamonds) of the lattices of (J) under a moving lattice input. (M) The directions drawn for R = 0.4 every 500 τ (seed 1), with the lines of the lattice (grey). (N) q against time for three confirmatory lattices (blue) and for the same seeds when, from 2,000 τ, a tenth of the recurrent input came from the connectivity being learned (vermilion). (O) Angle between the direction of propagation (unwhitened cross-correlation of interior snapshots 50 τ apart) and the nearest line of symmetry at every checkpoint at which the lattice moved.

**Figure S7.**
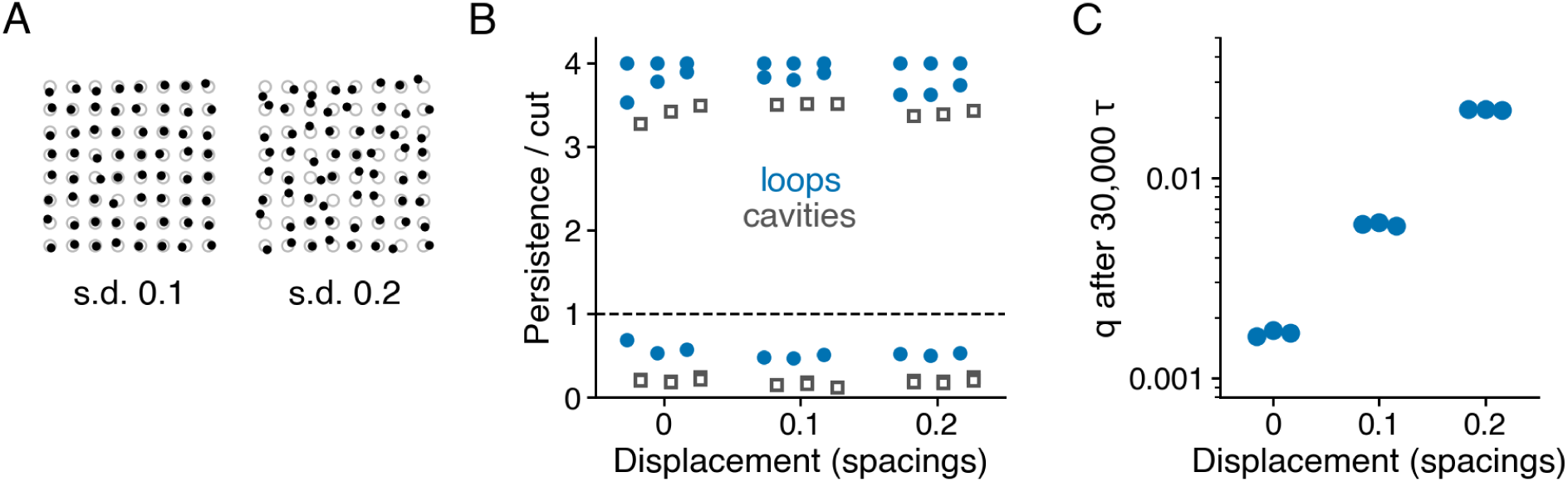
Irregular cell positions still allow tori to be learned when neurons normalise their input and excitability, related to Figure 2. (A) An 8 × 8 patch of the array with neurons displaced by a Gaussian of standard deviation 0.1 or 0.2 spacings (black; grey, regular positions). (B) Persistence of the three longest loops (circles) and cavities (squares) in the states visited under the gentle push, relative to the cut (dashed; as in Figure 2D), for lattices started 15° from the bias on the regular array and at displacements of 0.1 and 0.2 spacings; at each displacement the three networks are noise realisations on one irregular sheet, classed by topology alone. (C) q of each learned connectivity (Table S1).

**Figure S8.**
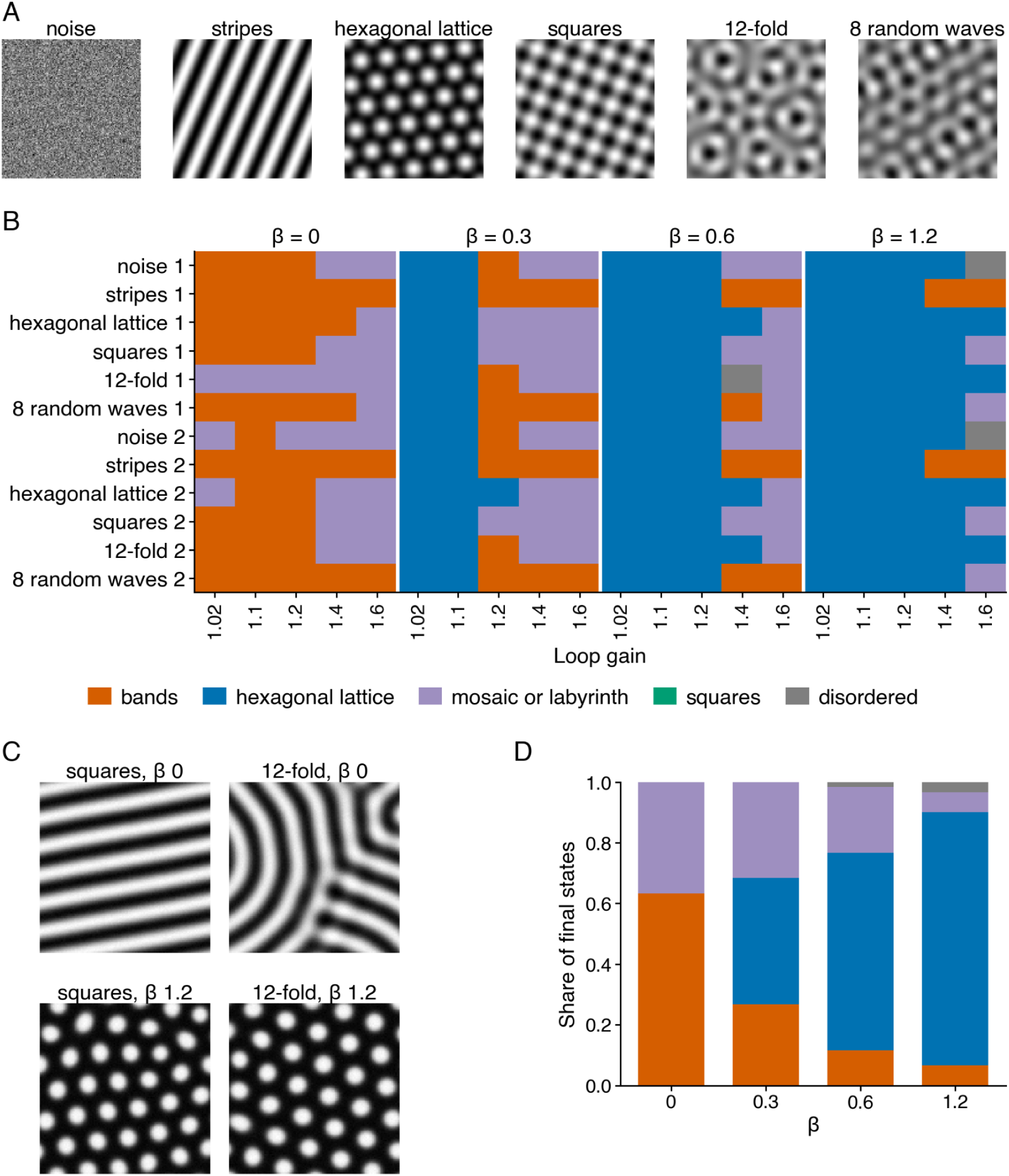
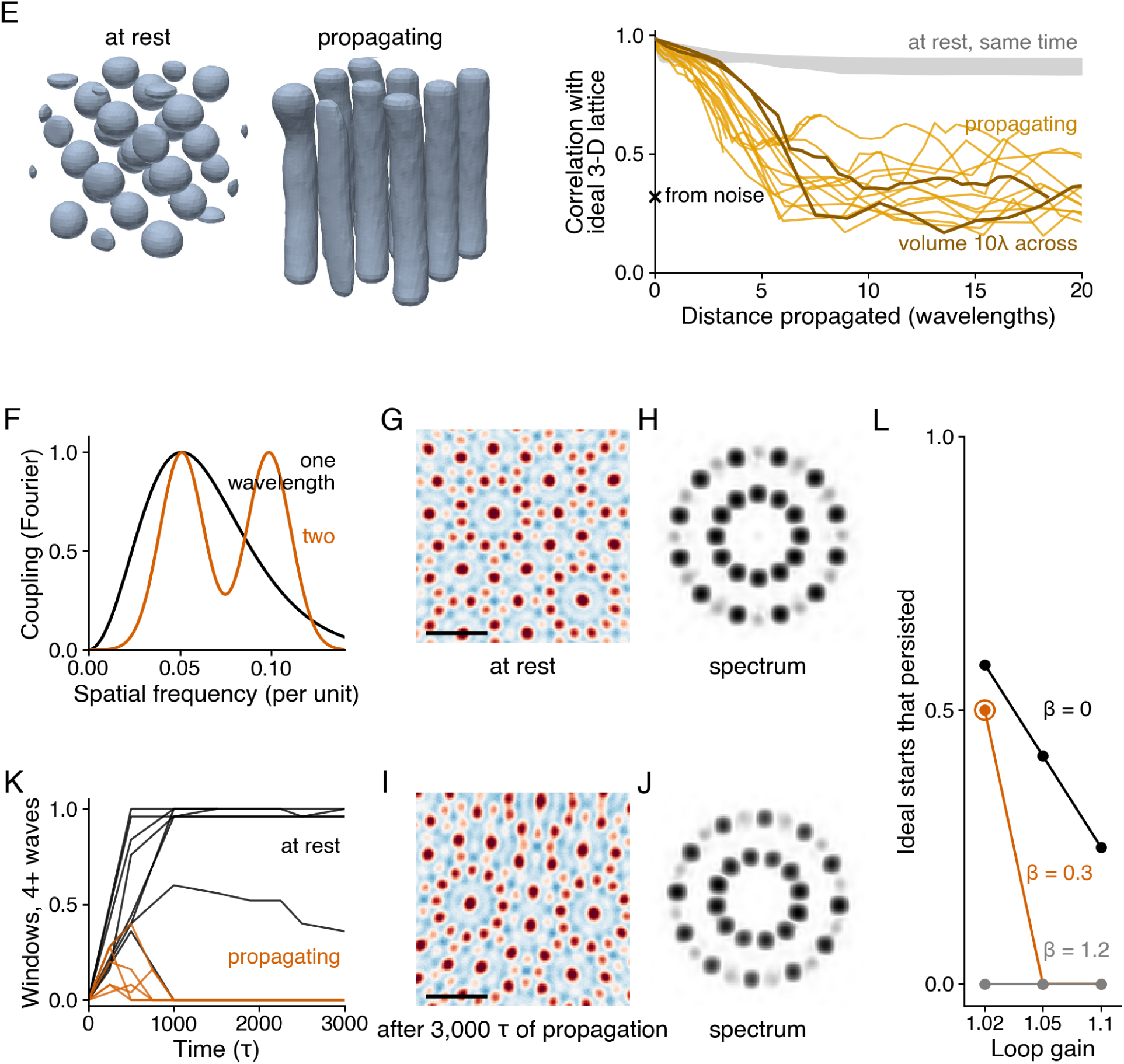
Sheets end as bands or lattices, and more complex patterns do not form while propagating, related to Figure 3. (A) The six kinds of start (one seed each), noise, ideal stripes, an ideal hexagonal lattice, ideal squares, an ideal twelvefold quasipattern, and eight superposed waves at random angles. (B) Final state of every start (rows; two seeds each) at each loop gain and β (columns) after 1,500 τ without plasticity, bias, or adaptation, classed by shape (bands straight or curved; no squares formed). (C) Final states from square and twelvefold starts at loop gain 1.1 with β = 0 and 1.2. (D) Share of final states in each class against β, pooled over loop gains and starts. (E) An ideal body-centred cubic lattice, whose wavevectors span three dimensions, in an open volume with the same coupling and response, after 8,000 τ at rest and after propagating 16 wavelengths (loop gain 1.05; bias 0.05 units), and its correlation with the ideal lattice against distance propagated in 16 runs in a volume six wavelengths across and two in one ten across; grey band, the resting lattice at the same loop gain and times; cross, the volume started from noise. (F to L) A coupling with two length scales. (F) Radial Fourier transform of the coupling used throughout (black) and of a coupling with equal maxima at wavelengths of 19.6 and 10.15 units (vermilion). (G, H) A quasipattern formed from noise at rest (loop gain 1.02, β = 0.3; bar, 40 units) and its power spectrum, with twelve peaks on each ring. (I, J) A quasipattern after 3,000 τ of propagation at the same loop gain and β, and its spectrum. (K) Share of windows holding four or more waves against time for noise starts as in G, at rest (black; two runs of the sweep to 1,500 τ and six with a new noise stream to 3,000 τ) and propagating (vermilion; six runs). (L) Share of twelve ideal quasipattern starts that persisted for 1,500 τ at rest, by loop gain and β; circle, the condition at which noise also formed a quasipattern (two of two runs in the sweep).

**Figure S9.**
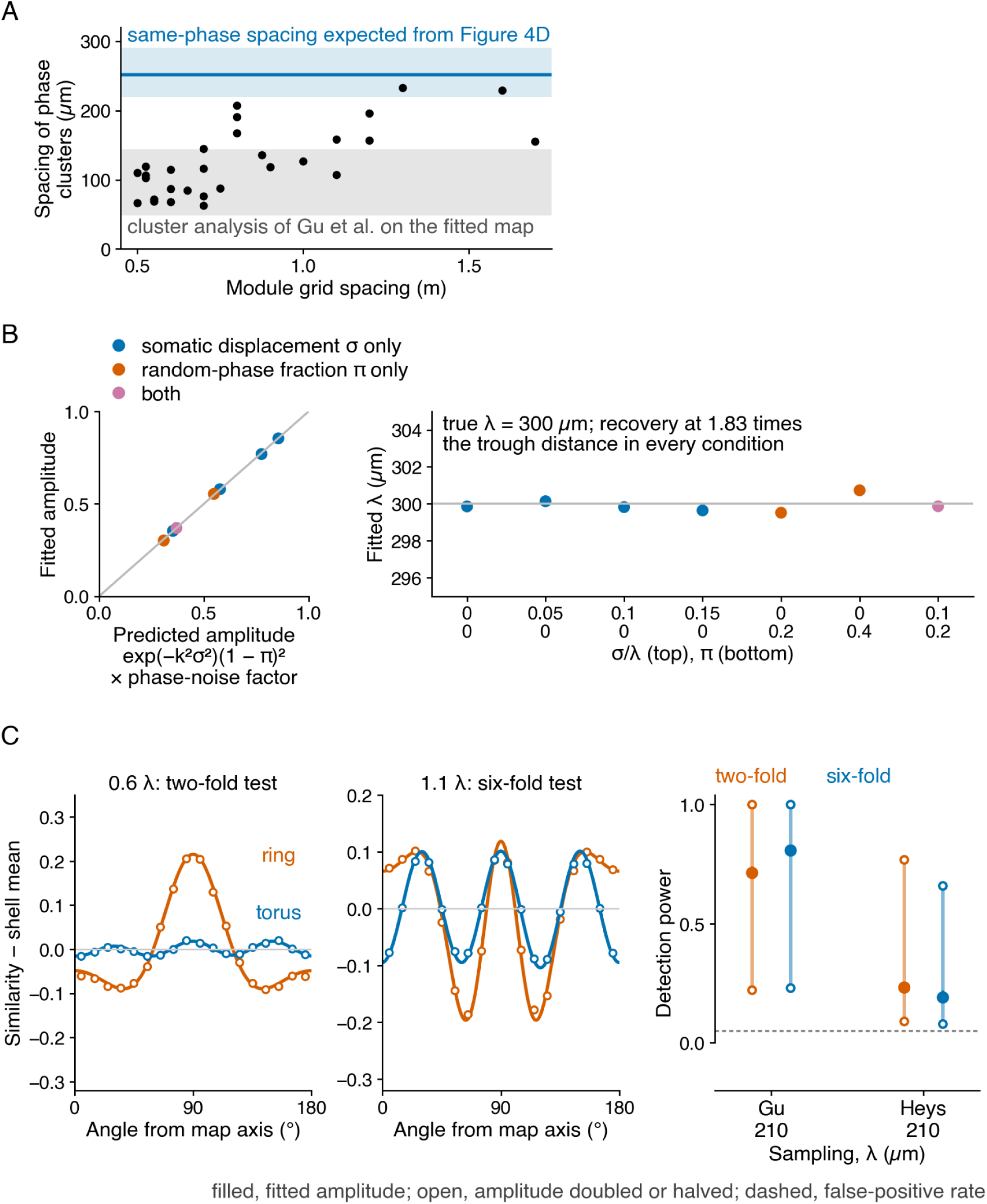
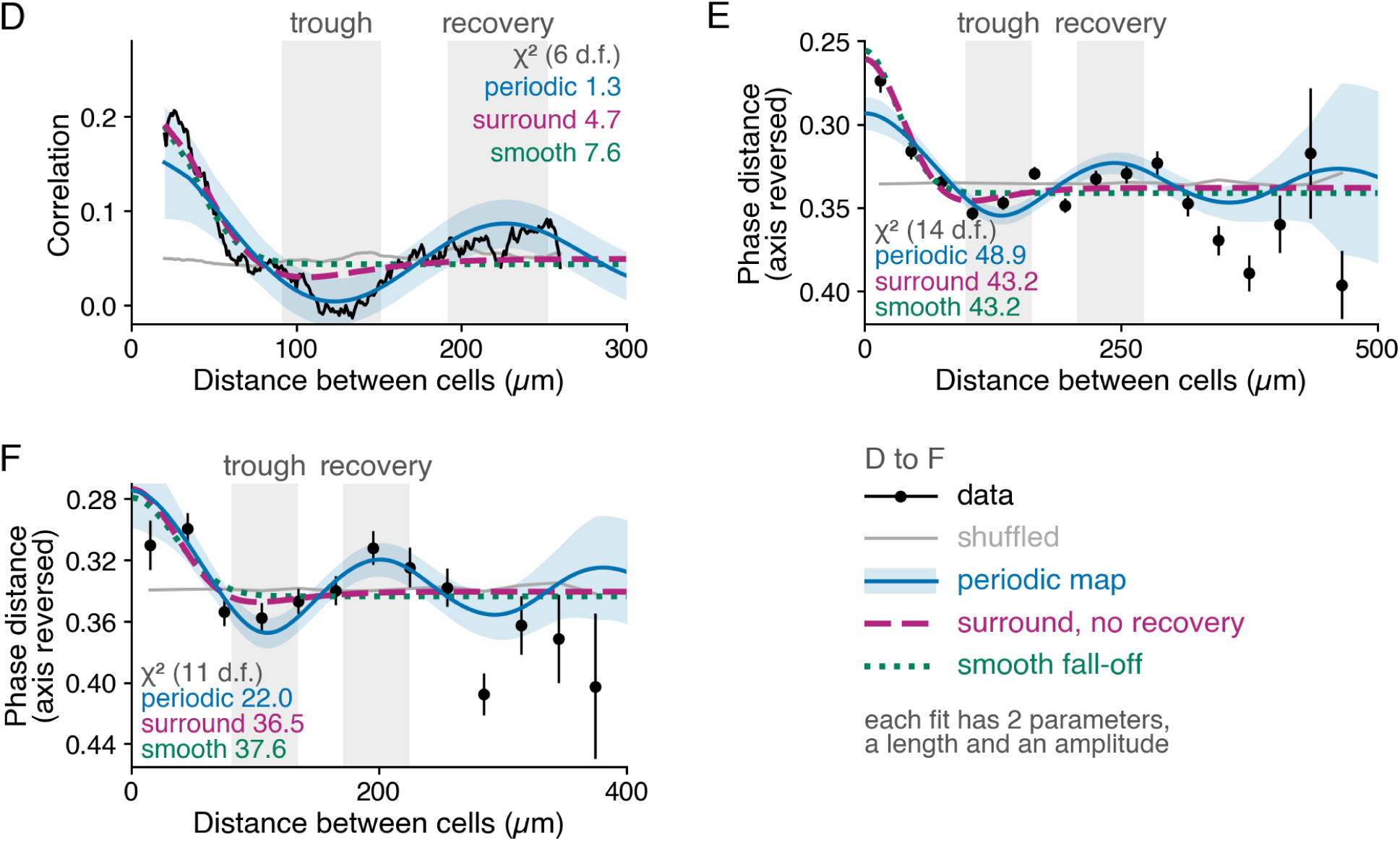
Checks on reading periodic maps from published data, fits to each curve, and a test for banded maps, related to Figure 4. (A) Re-drawn from Gu et al. (2018), spacing of the lattice of phase clusters against grid spacing (black; 29 modules), with the same-phase spacing, 2λ/√3, expected from the phase distances of E (blue; 95% interval), and the spacings returned by their cluster analysis, re-implemented, on simulated maps of the fitted wavelength and amplitude (grey; seven variants). (B) Measurement model (λ = 300 µm). Displaced cell bodies and cells with random phase scaled the profile (left) without changing the fitted wavelength or the ratio of the recovery and trough distances, 1.83 (right). (C) Left and middle, phase similarity (minus its mean) against direction of displacement relative to the map axis, in the trough (0.45 to 0.75λ) and recovery (0.95 to 1.25λ) shells, for a banded map (vermilion) and a lattice (blue). Lines, expected at λ = 210 µm and the fitted amplitude; circles, simulated maps sampled as by Gu et al. (2018), with map axes aligned, as only a simulation allows. Right, power of the two-fold test (vermilion; bands against a null of lattices) and the six-fold test (blue; a lattice against a null of bands) at the sampling of Gu et al. and of Heys et al. (95% bootstrap interval of the fitted amplitude about the size of the marker); dashed line, false-positive rate (0.05). (D) Re-plotted from Heys et al. (2014), the correlation between pairs of grid cells along a virtual track against their distance (black; 259 cells), with shuffled positions (grey) and the best fits of the periodic map (blue; λ = 202 µm; band, one standard deviation over simulated data sets), a surround without recovery (dashed), and a smooth fall-off (dotted), each fitted through a simulation of that study with two parameters (χ² on the panel). (E) Re-plotted from Gu et al. (2018), the mean phase distance of pairs of grid cells in the modules of smallest grid spacing (black; mean ± standard error; 10,246 pairs), on a reversed axis so that up is more similar, with the shuffled level (grey) and fits as in D (periodic map, λ = 218 µm). (F) As E, for the modules of next-larger grid spacing (their Figure S3J; 1,536 pairs in 11 data sets; periodic map, λ = 180 µm; band over 600 simulated data sets). In D to F, grey marks the trough and recovery windows of the periodic fit.

**Table S1.** The learning runs on the open sheet reported here, with their parameters and test results (provided as the first sheet of the spreadsheet Tables S1 and S4.xlsx, generated by make_supp_tables_v6.py from the run records) Sheet: geometry, edge profile and its width in units, and the width of the full-strength interior in units. Propagation to the nearest line is the median over the checkpoints of the run (every 2,000, 5,000, or 10,000 τ); it is not meaningful for bands, whose propagation along their stripes is invisible, and it is left blank for runs on an irregular sheet (off-grid jitter above 0), where the logged propagation, measured by a whitened phase correlation, reads close to zero although the pattern propagated (STAR Methods, ‘Pattern measures’). Runs stopped early (hexagonal lattices moved by adaptation and the bias from noise, and adaptation alone) are not listed; their checkpoints, parsed from their logs, are in open_learn_stopped_runs.json, and the runs with feedback during learning (Figure S6N and S6O) are L15hexfb_s21 to L15hexfb_s23, whose propagation is read instead from the unwhitened cross-correlation of the same snapshots (STAR Methods, ‘Feedback during learning’). Tracking gain is the released-drag test.

**Table S2.** The results of the model across the parameters and assumptions that were varied. Each row gives the values tested, the outcome, including any failure of the mechanism, and where it is reported. The row marked analytic was derived, not simulated, and the final group lists assumptions held fixed and not tested, or tested only in part. Symbols are as defined in the STAR Methods.

| Parameter or assumption | Values tested | Outcome | Where |
|---|---|---|---|
| Pattern formation |  |  |  |
| Loop gain, g | 0.91 to 4.01, each with β of 0 to 1.2 (10 seeds; 1,000 τ; full model) | At rest below threshold (every seed at 0.91 and 0.99); bands or a hexagonal lattice from 1.03 to 1.61, except distorted patterns at 1.61 with β = 1.2 (all 10 seeds agreeing in 27 of 30 conditions, 6 to 9 in the rest); bands far above (8 to 10 of 10 seeds at 1.81 to 4.01) | Figure 1B and 1D; Results, ‘A developing sheet forms bands…’ |
| Loop gain raised slowly through threshold, then lowered | 0.9 to 1.2 over 600 τ (10 seeds) and to 1.3 over 1,200 τ (30 seeds), and 1.20 down to 0.98 (30 seeds), at β = 1.2; up and down over 2,400 τ for lattices (β = 1.2) and bands (β = 0), 10 seeds each | Abrupt onset at 1.040 (amplitude sixfold within a 1% change), a hexagonal lattice in every seed; at 0.98, lattices persisted (30 of 30) but never nucleated (0 of 30); over 2,400 τ, the lattice appeared at 1.014 and persisted to 0.9, bands appeared at 1.029 and vanished at 1.003 | Figure 3C; STAR Methods, ‘Onset’; Results, ‘Properties of the sheet…’ |
| Adaptation and bias during pattern formation (full model) | The adaptation of the standard settings (m = 0.5) and bias (0.1 units), against neither, over the pattern map | Same majority class in all 30 conditions; the map shows the full model | Figure 1B; STAR Methods, ‘Pattern formation’ |
| Response asymmetry, β | 0, 0.15, 0.3, 0.6, and 1.2 (pattern map); 0 and 1.2 in learning, and 0.3 and 0.6 for lattices (seeds 21 to 23) | β = 0, bands at every loop gain; β > 0, a hexagonal lattice just above threshold in all 10 seeds, bands further above; in learning at β = 0.3 and 0.6, two tori and one ring of lattices each | Figure 1B; STAR Methods, ‘Pattern formation’; Table S1 |
| Response function | A sigmoid in place of tanh(gc + βc<sup>2</sup>), resting at a fraction r<sub>0</sub> of its range from 0.5 (middle of the curve) to 0.1, with and without adaptation and bias | Full model, r<sub>0</sub> = 0.5, bands at every loop gain; 0.4, lattices to 1.11, bands from 1.41; 0.3 and 0.2, lattices at every loop gain (6 to 10 of 10 seeds); 0.1, a lattice at 1.03, bumps mixed with bands above; without adaptation or bias, lattices at every loop gain for 0.3 to 0.1 | Figure S1E; STAR Methods, ‘Pattern formation’ and ‘Model’ |
| Input beyond the turnover of the quadratic term, c < −g/(2β) | Pattern map without adaptation or bias (β 0 to 1.2, loop gains 1.02 to 1.6; seed 1); propagating lattices under each combination of adaptation and bias | None at β ≤ 0.6 or loop gains below 1.2; 0.1%, 0.7%, and 3.8% of units at 1.2, 1.4, and 1.6 (β = 1.2); propagating lattices stayed just above it | STAR Methods, ‘Model’ |
| Reach of inhibition, σ<sub>i</sub> | σ<sub>i</sub> = 4, 6, and 8 units, with σ<sub>e</sub> = σ<sub>i</sub>/2 (sharp-edged square, loop gain 1.10, seed 1) | Both patterns at each; wavelengths 13.1, 19.7, and 26.3 units (bands) and 13.4, 20.1, and 26.5 units (hexagonal lattices), about 3.3 σ<sub>i</sub> | Figure 1C; STAR Methods, ‘Pattern formation’ and ‘Wavelength and threshold of the pattern’ |
| Width and strength of inhibition relative to excitation, σ<sub>e</sub>/σ<sub>i</sub> and A<sub>i</sub>/A<sub>e</sub> (analytic) | σ<sub>e</sub>/σ<sub>i</sub> of 0.3, 0.4, 0.5, 0.6, and 0.7; A<sub>i</sub>/A<sub>e</sub> below or above (σ<sub>e</sub>/σ<sub>i</sub>)<sup>2</sup>; simulations used σ<sub>e</sub>/σ<sub>i</sub> = 0.5 and A<sub>i</sub> = A<sub>e</sub> | Critical wavelength 2.73, 3.01, 3.27, 3.52, and 3.76 σ<sub>i</sub>; a periodic pattern, not uniform activity, is most amplified only once A<sub>i</sub>/A<sub>e</sub> exceeds (σ<sub>e</sub>/σ<sub>i</sub>)<sup>2</sup>, a quarter here | STAR Methods, ‘Wavelength and threshold of the pattern’ |
| Sheet shape and edge (pattern formation) | Smooth-edged disc (margin of 60 units, 3λ) and sharp-edged square (20 units, 1λ); at test, edges fading over 20 to 100 units | Both patterns on both (wavelength about 20 units); drag tracking gain of the lattice 0.95 to 0.97 under the coupling of the sheet, whatever the edge | Figure 1B and 1C; Figure S6I; STAR Methods, ‘Sheet and coupling’ and ‘Edge’ |
| Starting state | Noise; ideal bands, hexagonal lattice, squares, or twelvefold quasipattern; eight waves at random angles; two seeds each at loop gains 1.02 to 1.6 and β 0 to 1.2 (240 runs) | Only bands, a hexagonal lattice, or, far above threshold, a coarsening mosaic of the two; no squares survived (114 of 117 two-dimensional states hexagonal), and no quasipattern met the criterion (three twelvefold starts at 1.4 and 1.6 kept a twelvefold spectrum in under half their windows) | Figure S8A to S8D; STAR Methods, ‘Other starting states’ |
| Propagation |  |  |  |
| Adaptation number, m (bands) | m = 0, 0.5, 1, and 2 with biases of 0.05 and 0.1 units; learning at m = 0, 0.5, and 2 | m = 0, bands turned along the bias, crept, and gave no ring; m = 0.5, 18 of 20 rings; m = 2, rings, one of three seeds not staying straight | Figure S3B; Figure S5A; Table S1 |
| Adaptation number, m (hexagonal lattices) | Adaptation alone; m = 0, 0.5, and 2 with biases of 0.1, 0.1, and 0.05 units | Strong adaptation alone moved a lattice at first (0.051 units per τ) and then turned it in place; with the bias, m = 0 or 0.5 kept its course, but m = 2 turned it towards a row, capturing lattices started 20° and 25° | Figure S6A to S6D; STAR Methods, ‘Adaptation’ and ‘Conditions for translation invariance’ |
| Bias strength, \|***δ***\| | 0 (with no adaptation), 0.05, 0.1, 0.15, and 0.2 units; 0.1 units, a two-hundredth of a wavelength, in the standard settings | 0 left the lattice still, giving a single point attractor; with adaptation, bands gave rings at 0.05 to 0.15 (higher q at 0.15) but not at 0.2, which turned them along the bias | Results, ‘Plasticity learns the autocorrelation…’; STAR Methods, ‘Learning runs’ |
| Bias direction relative to the hexagonal lattice | Lattices set 2° to 28° from a wavevector (seed 1); 40 formed from noise at random angles (confirmatory and further sets) | In the confirmatory set, none of five lattices propagating within 3.5° of a line of symmetry gave a torus and all but one of the other 15 did; over all 40, none of eight within 2°, three of five at 2.9° to 3.5° and 22 of 27 further from every line (Table S4); propagation 2° from a row gave a ring of lattices | Figure S3C; Table S1 |
| Direction statistics of the bias | Fixed, or redrawn every 500 τ or 2,000 τ from von Mises distributions with R = 0.8 or 0.4 (0.4, about the spread of retinal waves); bias alone; two seeds | Orientation held, but q was higher (0.0037 to 0.011, against 0.0012 and 0.0016 fixed; Table S1) and only one of six networks followed a moving input around both circles; bands no better | Figure S6J to S6M; Results, ‘Propagating bands give rise…’ |
| Learning |  |  |  |
| Plasticity window, τw | 3,000 to 60,000 τ; 30,000 against 60,000 τ, each over 120,000 τ, on the same six lattices | Each window learned three tori, and two of the three lattices propagating within about 1° of a line gave rings of lattices under both | Results, ‘Propagating bands give rise…’; Table S1 |
| Learning duration, T (changed with τw) | 30,000 τ with τw = 10,000 τ (first set) against 60,000 τ with τw = 15,000 τ (confirmatory set); 20 seeds of each pattern in each | Rings 13 then 18 of 20, tori 13 then 14 of 20 (25 of 40 with 20 further lattices); in screens, the longer pair rescued five of five failed band networks and five of six lattices at hard angles | STAR Methods, ‘Learning runs’; Table S1 |
| Time step, Δt | 0.05 τ against 0.1 τ (confirmatory settings, seed 21, a pair of runs separate from the confirmatory network) | Lattice speed at the last checkpoint changed by under 0.3% (0.1115 against 0.1118 units per τ; run medians 0.1085 and 0.1112); both connectivities were tori (weaker tracking gain 0.992 and 0.998; q 0.0023 and 0.0011) | STAR Methods, ‘Model’ |
| Cell positions (irregular array) | Units displaced at random by σζ = 0.1 or 0.2 units (one field of displacements, so three noise realisations on one irregular sheet at each), input and excitability normalised; lattices started 15° from the bias, bands from noise (seeds 41 to 43) | Lattices propagated faster than on the regular array and turned (0.18 against 0.11 units per τ; 8.6° and 10.1° in 25,000 τ, against 0.5°), yet gave a torus, by topology alone, in 3 of 3 networks at each displacement (Figure S7A to S7C); bands gave a ring in 3 of 3 at 0.1 and, at 0.2, one ring and two networks with one or two extra loops just above the cut (at most 1.35 times it) | Results, ‘Propagating bands give rise…’; Table S1 |
| Feedback of the learned connectivity during learning | A tenth of the recurrent input from the learned connectivity (η = 0.1, from 2,000 τ) against none; confirmatory settings, three seeds, 60,000 τ | q rose to between 0.46 and 0.68 by 60,000 τ, against 0.0013 to 0.0036 with the learning synapses silent (Figure S6N and S6O; Table S1) | Results, ‘Plasticity learns the autocorrelation…’; STAR Methods, ‘Feedback during learning’ |
| Learning rule | Covariance rule against a plain Hebbian rule on firing rates, with the summed input weight of each unit held at zero by subtraction (confirmatory settings; seeds 21 to 25 of each pattern) or at one by division (smaller square; seed 1) | Subtraction gave the same translation averages (r ≥ 0.99994) and as many rings (5 of 5) and tori (4 of 5) as the covariance rule, although two lattices changed class, one each way, and q was 2 to 89 times higher; division left the weights non-negative and nearly uniform, and no pattern formed | Results, ‘Propagating bands give rise…’; STAR Methods, ‘Learning rule’ |
| Edge sharpness during learning | Square fading over 1λ (sharp) against 3λ; strong adaptation with a bias of 0.05 units (three seeds) or weak adaptation and the bias (two seeds) | A sharp edge held rows of bumps at fixed distances from the sides; q rose, and four learned connectivities pinned the pattern | Figure S6F and S6G; Table S1 |
| Shape and size of the sheet | Square and disc, both fading over 3λ; discs 200 or 300 units across (10.2λ or 15.3λ) | The square behaved like the disc (q 0.0048; tracking gain 0.93); position-specific structure was strongest at the rim of both discs | Results, ‘Propagating bands give rise…’; Figure S5G; Table S1 |
| Edge sharpness at test | Edges fading over 1λ or 3λ, with the learned translation average | A 1λ edge held back the rigid lattice of the learned translation average (tracking gain 0.54) and a 3λ fade did not (0.90 to 0.92) | Figure S6I; STAR Methods, ‘Edge’ |
| Position-specific structure in the learned connectivity | The imprint D learned on the sharp-edged square, added to the translation average as W̄ + αD with α from 0 to 1; whole, near the edge only, or further in only | Tracking gain 0.75 at q = 0.0023 and 0.01 at q = 0.009; the interior part pinned (0.007), whereas the part within two wavelengths of the edge did not (0.82) | Figure S6H; STAR Methods, ‘Edge’ |
| Three-dimensional volume | Open cylinders six or ten wavelengths across and as tall; body-centred cubic start; biases of 0.005 to 0.1 units, m of 0, 0.5, and 2, β of 1.2 and 2.0 | The lattice held at rest just above threshold but, once propagating, gave way to columns or a patchwork in all conditions but one; the one learning run supported only lamellae | Figure S8E; STAR Methods, ‘Three dimensions’ |
| Not tested |  |  |  |
| Noise strength, σ | 0.02 in learning and pattern formation | Not tested | STAR Methods, ‘Model’; Table M1 |
| Time constant of adaptation, τa, apart from its strength, Ja | τa = 50 τ; m set by Ja (0.01 for m = 0.5; 0.04 for m = 2) | Not tested; the thresholds depend on Ja and on τ/τa separately | Table M1; STAR Methods, ‘Wavelength and threshold of the pattern’ |
| Loop gain during learning | 0.10 to 0.12 above threshold (g = 1.10 to 1.14) | Not tested | STAR Methods, ‘Propagation’; Table M1 |
| Shape of the coupling in simulation | σ<sub>e</sub> = σ<sub>i</sub>/2 and a coupling summing to zero in every simulation; σ<sub>i</sub> = 6 units for learning on the sheet | Varied only analytically (above) | STAR Methods, ‘Sheet and coupling’; Table M1 |
| Bands moved by adaptation without a bias | Adaptation alone was reported for hexagonal lattices only | Not tested | STAR Methods, ‘Propagation’; Results, ‘Plasticity learns the autocorrelation…’ |
| A stronger bias against strong adaptation | 0.05 units in learning under strong adaptation; 0.1 and 0.2 units in a probe without learning | Lattices still turned to bring a line of symmetry onto the bias (−0.2° to +5.9° at 0.1 units and +0.2° to +8.9° at 0.2 units in 20,000 τ) | Results, ‘Propagating bands give rise…’; STAR Methods, ‘Adaptation’ |
| Spiking units, separate excitatory and inhibitory populations, and spike-timing-dependent plasticity | One population of units described by activity rather than spikes; rate-based Hebbian rules (above) | Not tested | Results, ‘A developing sheet forms bands…’; Discussion |
| Activity in bursts separated by silence | The pattern propagated without pause for 10 to 20 min | Not tested | Discussion |
| Cell-to-cell heterogeneity, and random or sparse coupling | Units identical in loop gain, response asymmetry, and adaptation; disorder entered only through cell positions | Not tested, apart from cell positions (above) | STAR Methods, ‘Model’ and ‘Irregular cell positions’ |
| Reach of the learned connections | 49 × 49 window, radius 24 units, corners reaching 1.7λ | Not tested | STAR Methods, ‘Learning’; Table M1 |

**Table S3.** Properties of the sheet determine which attractor one developmental rule configures.

| **Property of the sheet** | **Biological counterpart** | **Pattern** | **Attractor learned** |
|---|---|---|---|
| Loop gain below threshold | weak recurrent excitation and inhibition, or low excitability | none | none (no pattern to learn from) |
| Symmetric responses; propagation across the bands | cells operating in the linear range of their input–output curve; adaptation or other slow negative feedback | bands | a ring (head direction cells) |
| Asymmetric responses near threshold; propagation oblique to the lines of symmetry of the lattice | cells operating near their firing threshold; waves with a consistent, biased direction | hexagonal lattice | a torus (grid cells) |
| As above, with propagation along a line of symmetry of the lattice | as above, with waves along a line of the lattice, or strong adaptation turning a row onto them | hexagonal lattice | a ring of lattices (cells firing in bands) |
| An edge where activity fades over several wavelengths | a module border where excitability or connectivity declines gradually | unchanged | the attractor above; a sharp edge pins it |
| Reach of inhibition | length constant of disynaptic inhibition | wavelength 3.27 times the reach | spacing of the phase map in the tissue |

**Table S4.** The topology of every learned network under the settings of the analysis and the pushes that were varied. Second sheet of Tables S1 and S4.xlsx, for the 20 band and 40 lattice networks of Figure 2D. Each cell gives the numbers of loops and cavities (b1, b2) found by persistent homology, shaded blue for a torus (2, 1), vermilion for a ring (1, 0) and grey otherwise. Standard, the first six principal components, 600 states and a cut of a quarter of the longest loop (20 shuffles; Figure 2D); 4, 8 or 10 components, 400 states, and cuts of 0.2, 0.3 or 0.4 of the longest loop were each varied alone (10 shuffles); push 0.2 and 0.6, a push of 0.2 or 0.6 units in place of 0.4 (seven networks). Fixed criteria, the class by the criteria fixed in advance (STAR Methods, ‘Quantification and statistical analysis’), bands 21 to 25, not tested after relearning, taking the class of the confirmatory networks of the same seeds (all rings); smallest winding, the median over plasticity windows (τw) of the fewest cycles through which a wave of the lattice, or the phase difference of two of its waves, turned within one window; from line, the median angle between the direction of propagation and the nearest line of symmetry; mobility, the two-axis mobility (STAR Methods). Stable, the same class (ring, torus, or neither) under every setting of the analysis, pushes excluded, so that a network whose counts changed without ever forming a ring or a torus was stable. Every loop and cavity that outlived the cut was counted, however close to it.

